# The archaeal histone HMfC bridges DNA through tetramerization of its C-terminal coiled-coil

**DOI:** 10.64898/2026.12.16.774567

**Authors:** Marc Kenneth M. Cajili, Samuel Schwab, Yimin Hu, K.K. Sriram, Robert Reichelt, Paul J. Hensbergen, Peter van Veelen, Dina Grohmann, Marcus D. Hartmann, Fredrik Westerlund, Vikram Alva, Birte Hernandez Alvarez, Remus T. Dame

## Abstract

Histones are key architectural components of chromatin in eukaryotes and many archaea. In eukaryotic nucleosomes, DNA wraps around a histone octamer, whereas canonical archaeal histone dimers can assemble along DNA to form extended structures known as hypernucleosomes. In addition to the well-characterized canonical histones HMfA and HMfB, the hyperthermophilic model archaeon *Methanothermus fervidus* encodes HMfC, a member of the coiled-coil histone family. Here, we report the 2.15 Å crystal structure of the HMfC homotetramer. The C-terminal helices of its four subunits form an antiparallel coiled coil with a histone-fold dimer at each end. Using a combination of *in vitro* assays and *in silico* modeling, we further demonstrate that HMfC can bridge and compact DNA. The isolated histone-fold domain binds DNA as a dimer, whereas efficient DNA bridging requires the C-terminal extension. In single-molecule nanochannel experiments, HMfC compacted both linear and circular DNA, reducing the mean extension of λ-DNA molecules by half. Together, these findings show how the C-terminal extension of HMfC couples two DNA-binding dimers to bridge separate duplexes, suggesting a common mechanism for DNA bridging by archaeal coiled-coil histones.

## Introduction

Histones are DNA-binding proteins found in all domains of life and play an important role in chromatin organization (1). They share a conserved fold comprising three α-helices connected by two short loops (2). The histone fold likely predates the divergence of bacteria and archaea (3, 4). In eukaryotes, two H2A-H2B dimers and an (H3-H4)_2_ tetramer assemble into an octameric protein core around which ∼150 bp of DNA is wrapped, forming the canonical nucleosome — the fundamental unit of eukaryotic chromatin (5, 6). Some eukaryotic histones have positively charged N-terminal extensions that undergo post-translational modifications to modulate chromatin accessibility and hence regulate DNA transactions (7).

In archaea, histones have a simpler structure compared to their eukaryotic counterparts in that they generally lack N-terminal extensions. Notable exceptions are some histones from Asgard archaea that possess highly basic N-terminal extensions (8–10). It remains unclear whether these extensions influence chromatin structure and gene regulation in ways similar to the N-terminal tails of eukaryotic histones (Henneman et al., 2018; Hocher & Warnecke, 2024; Stevens et al., 2020; Van Hooff & Dame, 2026). Nevertheless, since Asgard archaea are considered to be the closest prokaryotic relatives of eukaryotes (11), these histones may give insight into the evolution of histones and histone-based chromatin organization.

While canonical archaeal histones can wrap DNA into nucleosome-like structures, these are distinct from their canonical eukaryotic equivalents. Early crosslinking experiments on methanogenic histones showed that canonical archaeal histones form chromatin-associated tetramers spanning 60 bp of DNA (12), and micrococcal nuclease (MNase) digestion experiments in *Thermococcus kodakarensis* have shown that the sizes of DNA protected from digestion are multiples of 30 bp (13). From these observations, and consistent with the known binding properties of histones, it was proposed that archaeal histone dimers multimerize on DNA (14). This was confirmed in subsequent experiments, showing that histone dimers assemble DNA into a continuous superhelix that theoretically can extend indefinitely, a structure called a hypernucleosome (8, 15, 16).

Recent studies have revealed considerable diversity among archaeal and bacterial histones (1, 17, 18). Based on sequence analysis and structure prediction, these prokaryotic histones have been classified into 24 different groups, with nucleosomal histones and α3-truncated histones (α3 histones) as major families (1, 17, 18). Also notable are the doublet histones which contain two tandem histone-fold domains in a single protein. Initially found only in archaea, doublet histones were also observed across diverse lineages in bacteria (3, 19). Other bacterial histones have since been identified and have been implicated in chromatin organization (20, 21). The large diversity of histone-fold proteins is intriguing and may hold clues to chromatin evolution and the emergence of eukaryotes and complex life (4, 10, 22).

Non-canonical prokaryotic histones often exhibit structural properties that differ from those of canonical counterparts. α3 histones constitute the second-largest family of prokaryotic histones, comprising five different histone groups. They are defined by a truncated α3 helix that typically spans three to four amino acids, compared with ten amino acids in nucleosomal histones. Face-to-face (FtF) histones, the largest group in the α3 family, form symmetric tetramers in which two dimers interact on both sides to form a planar torus, an arrangement distinct from that of nucleosomal histones (17). The FtF histones HTkC from *Thermococcus kodakarensis* (23) and HLp from *Leptospira perolatii* (21) have been shown to wrap DNA and to form structures distinct from hypernucleosomes at high protein:DNA stoichiometries. Interestingly, HTkC and HLp differ in whether they form a higher-order complex or not (21, 23).

Four groups of non-canonical histones have been predicted to bridge DNA duplexes based on their quaternary structures (17). The first experimentally characterized example, MJ1647 from *Methanocaldococcus jannaschii*, belongs to a group exclusively found in *Methanococcales*. Ofer et al. determined the crystal structure of the MJ1647 dimer and showed that its C-terminal extension mediates tetramerization in solution (24). Their AlphaFold2 model, supported by mutagenesis, suggests that conserved salt bridges stabilize a predominantly hydrophobic interface between the two dimers. DNA bridging can bring distant segments of the same DNA molecule together to form loops, contributing to higher-order chromatin organization (25, 26). In archaea and bacteria, DNA bridging has more commonly been associated with non-histone chromatin proteins (generally referred to as nucleoid-associated proteins, NAPs) (27–31).

Here, we characterize HMfC, a non-canonical histone from *Methanothermus fervidus* that belongs to the coiled-coil (CC) histone family (17). CC histones occur across several archaeal phyla (17, 18) and are characterized by the eponymous coiled-coil-forming domain at the C-terminal end relative to the histone fold. Many also have negatively charged tails at one or both termini that may inhibit DNA binding by occluding the positively charged DNA-binding surface (17). Notably, HMfC lacks these tails, which makes it a useful model for studying the baseline mechanism of CC histone-DNA interactions in archaea.

We combined X-ray crystallography with biochemical assays to show that HMfC forms tetramers. To our knowledge, the crystal structure of HMfC is the first experimentally determined tetramer structure of a CC histone. It reveals how the extended C-terminal α-helices assemble into a coiled coil that joins two histone dimers. Using tethered particle motion assays, nanofluidic experiments, DNA-bridging assays, and molecular modeling, we demonstrate that HMfC tetramers bridge and compact DNA, and molecular modeling suggests how the tetramer can engage two DNA duplexes. Together, these findings indicate how HMfC could contribute to archaeal chromatin organization through DNA bridging.

## Materials and Methods

### Cloning, protein expression, and purification

Recombinant HMfC was purified as previously described (17). Circular dichroism (CD) spectroscopy and intact protein liquid chromatography-mass spectrometry (LC-MS) was done to confirm protein identity and verify protein integrity.

The truncated HMfC (HMfCΔC) was generated by PCR amplification of pRD551 excluding the sequence corresponding to residues 71 to 110 of *hmfC*. The amplified product was self-ligated, producing pRD647 and transformed into *E. coli* DH5α. An HMfC derivative with point mutations in the C-terminal extension (HMfC mut-CTD) was also made using overlap PCR on *hmfC* gene with primers containing the substitutions R81A, K90A, D94A, and E99A (Supplementary Table 1). The resulting product was cloned into a pET30b expression vector through Gibson assembly, generating pRD657. The sequence of the resulting plasmids was verified through Sanger sequencing (Baseclear) and the plasmids were deposited into Addgene (insert Addgene number here). The plasmids were transformed into *E. coli* BL21 (DE3) pLysS through heat shock for recombinant expression. For overexpression of the proteins, Lysogenic broth (LB) with 50 µg/mL kanamycin and 25 µg/mL chloramphenicol was inoculated with 1% (v/v) of an overnight starter culture of the transformed cells. The culture was grown at 37 °C and 200 rpm and IPTG was added to a final concentration of 1 mM upon reaching an OD_600_ of 0.6. After a further 3-hour incubation, the cells were harvested at 7510 x g for 30 min at 4 °C. The cell pellet was resuspended in 25 mM Tris-HCl, pH 8, 1.5 M NaCl, 10 % glycerol, and stored at -70 °C. The frozen pellets were thawed and PMSF and DNase were added. Lysis was done with a Stansted Pressure Cell Homogenizer S-PCH-10 (Homogenizing Systems Ltd.) at 310 MPa. The lysate was centrifuged at 16,000 x g for 30 minutes at 4 °C. The supernatant was filtered and diluted 4x with binding buffer (25 mM Tris-HCl, pH 8, 150 mM NaCl, 10% glycerol) and loaded on a pre-equilibrated 5 mL Hitrap Heparin HP column (Cytiva). A 50 mL gradient from 150 mM to 1.5 M NaCl in binding buffer was applied, and the eluent was collected in 1 mL fractions. After SDS-PAGE verification, the fractions containing the protein were pooled and concentrated using Microsep® Advance 3000 MWCO centrifugal concentrators (Pall Corporation). The concentrated sample was applied to a Superdex 75 Increase 10/300 GL size exclusion column equilibrated with 25 mM Tris-HCl, pH 7.0, 300 mM KCl, 10% glycerol. The protein present in the collected fractions corresponding to the peak was then characterized with SDS-PAGE and intact protein LC-MS and stored at −70 °C. The protein concentration was determined using a Qubit 3 Fluorometer (Thermo Scientific).

### Size exclusion chromatography – multi-angle light scattering (SEC-MALS)

SEC-MALS was done with a miniDAWN TREOS and Optilab^TM^ dRI detector (Wyatt Technology) coupled to a 1260 Infinity II HPLC system (Agilent). Samples were loaded at 0.75 mL/min into a Superdex Increase 75 10/300 column (Cytiva) with 50 mM Tris-HCl, pH 7 and 200 mM NaCl as buffer. ASTRA software (Wyatt Technology) was used to process and analyze data.

### Circular dichroism (CD) spectroscopy

Circular Dichroism (CD) measurements were done on a 40 µM protein sample in 10 mM K_3_PO_4_ at pH 7 with a Jasco J-1500 CD spectrometer in a 1 mm quartz cuvette. Spectra were measured from 260 nm to 200 nm with the following settings: 100 nm min^-1^ scanning speed, 0.1 nm data pitch, 1 s digital integration time; and 1 nm bandwidth. Individual spectra were obtained from 20 °C to 90 °C at 10 °C intervals. Five scans were recorded and averaged for each measurement.

Raw CD data was converted to mean residue ellipticity following Equation 1:

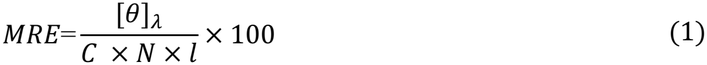

where [*θ*]*_λ_* is the observed ellipticity in degrees at wavelength *λ*, *C* is the concentration of protein, *N* is the number of peptide bonds, and *l* is the pathlength.

### Crystallization, data collection, and structure determination

HMfC purified in 20 mM Tris, pH 7.0, 300 mM NaCl, 10% (v/v) glycerol, and 1 mM β-mercaptoethanol was subjected to crystallization screening. Initial trials were conducted in 96-well plates using the sitting-drop vapor diffusion method, with 600 nL drops containing a 1:1 mixture of protein and reservoir solutions from commercial screens. Optimization of promising conditions at a protein concentration of 127.9 µM yielded well-ordered crystals, with the best-diffracting crystals obtained from a reservoir solution containing 0.1 M Tris (pH 8.5), 0.2 M Li_2_SO_4_, and 26% (v/v) PEG 400. Crystals were cryoprotected by transfer into reservoir solution supplemented with 15% (v/v) glycerol, loop-mounted, and flash-cooled in liquid nitrogen prior to data collection.

X-ray diffraction data were collected at 100 K on beamline ID23-1 at the European Synchrotron Radiation Facility (ESRF, Grenoble, France) using a wavelength of 0.8856 Å and an EIGER X 16M hybrid pixel detector (Dectris Ltd., Switzerland). Diffraction data were indexed, integrated, and scaled in space group P1 to a maximum resolution of 2.15 Å using XDS (32).

The structure was solved by molecular replacement using MOLREP (33). A model of the HMfC histone fold dimer (residues 1**–**70), predicted by AlphaFold-Multimer, was used as the search model, identifying four such dimers in the asymmetric unit (ASU) (34, 35). Subsequent refinement revealed additional interpretable electron density corresponding to the flexible linker region and the C-terminal coiled-coil domain, which were built manually in Coot based on the sequence (36). The structure was completed through iterative cycles of manual model building in Coot and restrained refinement in REFMAC5 (36,37). The final structure was well resolved for the structured core of all chains, with only short terminal segments lacking electron density, revealing two homotetrameric assemblies within the ASU.

Data collection and refinement statistics are summarized in Supplementary Table S3. Atomic coordinates and structure factors have been deposited in the Protein Data Bank (PDB) under accession code 9TK4. Structural figures were generated using PyMOL (The PyMOL Molecular Graphics System, version 3.1.1, Schrödinger, LLC).

### Electrophoretic mobility shift assay (EMSA)

To examine DNA-binding, GeneRuler Ultra Low Range DNA Ladder (ThermoFisher Scientific) was used as a substrate for EMSA. This permits approximation of the length of DNA fragments required for protein binding. The 150 bp fragment was generated by PCR amplification using pRD121 as template (15). The sequences of the oligonucleotides used for PCR amplification are available in the Supplementary Information (Supplementary Table 4).

The DNA substrates were mixed with either HMfC or HMfCΔC in 50 mM Tris-HCl, pH 7.0, 75 mM KCl, 14.5% glycerol at the indicated weight ratios and incubated at room temperature for 30 min. Subsequently, the samples were separated on a 7% polyacrylamide (0.5x TBE) gel for the 150 bp fragment or a 10% polyacrylamide (0.5x TBE) gel for the ladder substrate at 120V and 4 °C with 0.5x TBE as the running buffer.

### Ligase-mediated circularization assay

The ligase-mediated circularization assay was performed as previously described (20). The assays were performed using a 240 bp linear DNA fragment comprising the first 240 bp of the DNA substrate used in the TPM experiments. The 240 bp substrate was generated by PCR amplification of pRD121 (15). The sequences of the oligonucleotides are available in the Supplementary Information. 300 ng of the DNA substrate was mixed with HMfC or HMfCΔC at the indicated protein/DNA weight ratios in 50 mM Tris, pH 7.0, 75 mM KCl. Following incubation at room temperature for 30 min, MgCl_2_, ATP, DTT, and T4 DNA ligase were added to final concentrations of 10 mM, 1 mM, 10 mM, and 0.2 U/µL, respectively, in a total volume of 100 µL and incubated for 24 h at room temperature. The DNA was purified by phenol/chloroform extraction followed by ethanol precipitation. Half of the purified DNA was subjected to exonuclease V (New England BioLabs) treatment in CutSmart™ buffer (New England BioLabs), supplemented with ATP to a final concentration of 0.1 mM, for 20 min at 37 °C. Exonuclease V was inactivated by denaturation by incubation at 70 °C for 20 min. DNA samples were separated on a 2% TAE agarose gel.

### DNA bridging assay

DNA bridging assays were performed as previously described (38). Briefly, streptavidin-coated magnetic M-280 Dynabeads (Invitrogen) were resuspended in coupling buffer (20 mM Tris-HCl, pH 8, 2 mM EDTA, 2 M NaCl, 2 mg/mL acetylated BSA, 0.04% Tween-20) together with biotinylated DNA and incubated for 20 minutes at 25 °C at 1000 rpm in an Eppendorf Thermomixer. The beads coupled with DNA were then washed with and resuspended in incubation buffer (10 mM Tris-HCl, pH 7, 50 mM KCl, 5% v/v glycerol, 1 mM spermidine, 1 mM DTT, 0.02% Tween-20, 0.8 mg/mL acetylated BSA, 1 mM MgCl_2_). Radioactive ^32^P-labelled DNA substrate was added to the solution as well as the protein to be tested for bridging activity, followed by another incubation for 20 minutes at 25 °C at 1000 rpm. The beads were then collected using a magnetic stand, washed with and resuspended in counting buffer (10 mM Tris-HCl, pH 8, 1 mM EDTA, 200 mM NaCl, 0.2% SDS). Bridging of DNA was quantified by measuring the recovered activity using a Tri-Carb ® 2800TR Liquid Scintillation Analyzer (Perkin Elmer).

### Micrococcal nuclease digestion

The MNase assays were performed as previously described (20). In brief, 900 ng DNA was mixed with HMfC or HMfCΔC at the indicated protein/DNA weight ratios in 50 mM Tris, pH 7.0, 75 mM KCl. Following incubation at room temperature for 30 min, 4U of MNase (New England BioLabs) was added and incubation was continued in digestion buffer, provided by the manufacturer, for 12 min at 37 °C in a total reaction volume of 80 µL. The reaction was stopped with EDTA and SDS at a final concentration of 95 mM and 0.5%, respectively. The protected DNA was recovered by phenol/chloroform extraction, followed by ethanol precipitation. The purified DNA was dissolved in 5 µL nuclease-free water and separated on a 10% polyacrylamide (0.5x TBE) gel at 120 V for 1 h with 0.5x TBE as the running buffer.

### Tethered particle motion

Tethered particle motion experiments were performed as previously described (39) using a 47 % GC 685 bp DNA substrate in experimental buffer (50 mM Tris-HCl, pH 7, and 75 mM KCl). This DNA substrate was also used for the bridging assay and micrococcal nuclease digestion experiments. Each measurement was done in duplicate, and the root mean squared displacement (*RMS*) of each bead was calculated as

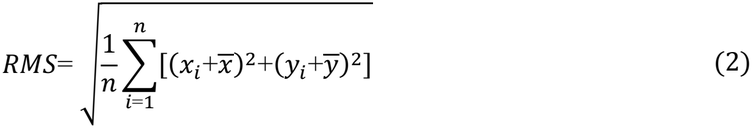

where *x* and *y* are the coordinates of the 2D position of the beads. From these values, an anisotropic ratio cut-off of 1.3 and a standard deviation cut-off of 0.8 were set to select for single tethered beads. The end-to-end distance (*EED*) was calculated for each tethered bead as

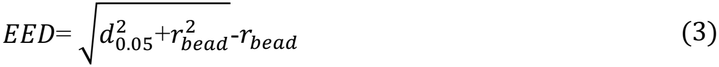

with *r_bead_* being the radius of the polystyrene bead and *d*_0.05_ the top 5% of distances furthest away from the midpoint. Means and standard deviations of the individual measurement series for each concentration were calculated by maximum likelihood estimation assuming a mixture Gaussian distribution. Outliers with a robust Z-score ≥ 3 or ≤ -3 were not considered for fitting.

The means of the two individual measurements were averaged for each measured concentration, and the standard deviations were error-propagated:

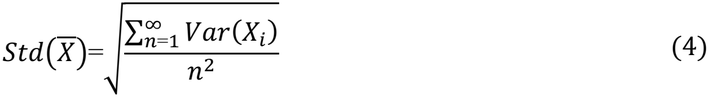

The data was plotted using Python with the Matplotlib package (40).

### Single-molecule nanofluidics assay

Samples were prepared by incubating HMfC and HMfCΔC with linear (λ-DNA, 48.5 kb, New England Biolabs) or circular (130 kb plasmid) DNA at a protein:DNA base pair ratio of 1:20 or 1:10 in 50 mM Tris buffer (pH 7.5) containing 75 mM KCl and 0.1% Tween-20 at 25 °C for 20 minutes. This was followed by YOYO-1 (Invitrogen) labelling of the DNA molecules at a dye:base pair ratio of 1:5 at 25 °C for 1 hour. For the control experiments (DNA only), the proteins were replaced with an equal volume of incubation buffer.

Experiments were performed using self-fabricated nanofluidic devices, as previously described (41–43), consisting of two microfluidic channels, each connecting two loading reservoirs. 200 nanofluidic channels span across the microfluidic channels. Each nanochannel is 150 nm in width, 100 nm in depth and 500 µm in length and the spacing between two consecutive nanofluidic channels is 800 nm. Images were collected using an inverted fluorescence microscope (Axio Observer Z1, Carl Zeiss AG, Germany) illuminated with a Colibri 7 LED light source (Carl Zeiss AG, Germany) with a 512 x 512 pixels, 16 µm^2^ EMCCD camera (Photometrics evolve, Teledyne Photometrics, USA). A FITC filter (470/20 nm excitation and 530/50 emission) was used. 20 frames (100 ms each) were collected for each molecule. Image analysis and plotting were performed using home-written MATLAB code (available upon request). Briefly, the images obtained were converted from *.czi to *.tiff file format, followed by generation of kymographs (2-dimensional images with DNA length in x-axis and time in y-axis) from the 20-frame images of individual DNA molecules. Kymographs were checked for DNA integrity, and DNA molecules that fragmented during image acquisition were discarded (42, 44).

### Molecular dynamics

For MD simulations, we used GROMACS (45) with the AMBER ff14sb-ParmBSC1 force field (46, 47). All systems were solvated in a dodecahedron box with a distance of at least 1.0 nm to the box boundary and with the TIP3P water model (48). Water molecules were replaced at random with Na^+^ and Cl^-^ ions to charge-neutralize the system. 75 mM of Na^+^ and Cl^-^ ions were additionally added. Energy minimization was performed using the steepest descent method for 5000,000 steps until the largest force was below 1000.0 kJ mol^-1^ nm^-1^. To equilibrate the solvent and ions, heavy atoms were position constrained for 100 ps at 298 K and 1 bar. The cutoff for van der Waals interactions was 1.1 nm. Electrostatic interactions beyond a cutoff of 1.1 nm were treated with the particle-mesh Ewald method using a grid spacing of 0.16 nm. Temperature and pressure were kept constant with the V-rescale thermostat (Bussi-Donadio-Parrinello thermostat) (49) and the Parrinello-Rahman barostat (50), respectively. Bonds were constrained with LINCS (51) and simulations were conducted in time steps of 2 fs.

The starting structure for the MD was constructed from the HMfC crystal structure (PDB: 9TK4) and the HMfB-DNA co-crystal structure (PDB: 5T5K) (Supplementary Fig. S1). On one HMfC tetramer, two DNA-bound HMfB dimers were superimposed using ChimeraX. Each DNA molecule was trimmed to a length of 43 base pairs, centered around a dimeric HMfC histone fold, and the HMfB proteins were removed. Any atoms that were missing on residues were filled in. The terminal phosphate groups of the DNA were removed.

Snapshots were collected every 40 ps from the last 250 ns of both runs and clustered on RMSD of all protein and DNA atoms with a cutoff value of 0.2 A (simulation #1) and 0.215 A (simulation #2) in GROMACS with the gromos algorithm (52). Clustering resulted in 42 (#1) and 56 (#2) clusters, the largest of which contained 3114 (#1) and 1096 (#2) snapshots (50% and 18% of all snapshots analysed during clustering). From the most abundant cluster, the central structure, i.e., the structure with the smallest average RMSD among all other structures of the cluster, was used as the representative structure of the MD in Figures 1c and 1d.

**Figure 1.**
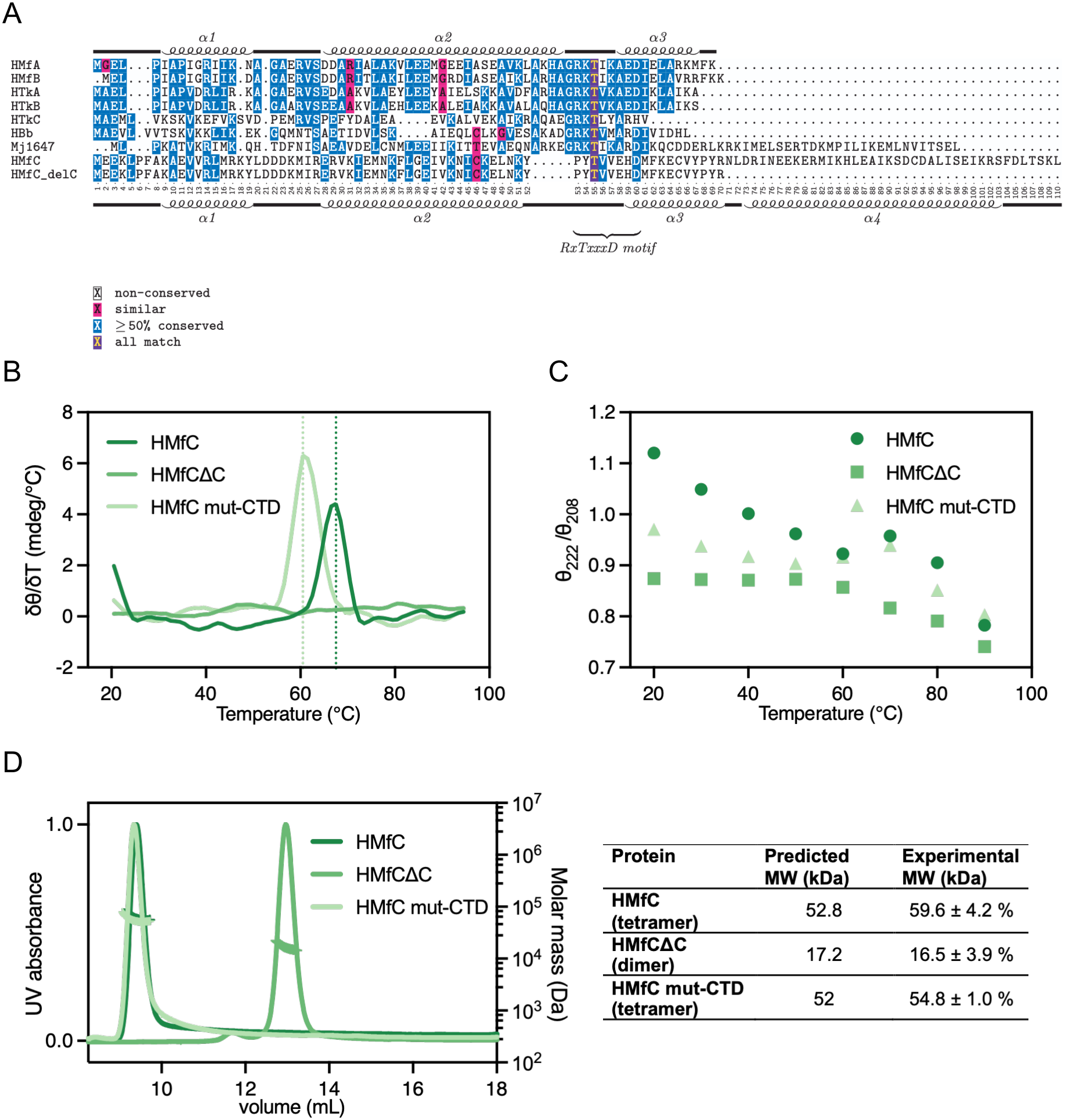
Sequence comparison and biophysical characterization of HMfC. **(A)** Multiple sequence alignment of HMfC and HMfCΔC, canonical archaeal histones (HMfA, HMfB, HTkA, HTkB), α3 histones (HTkC, HBb), and the bridging histone MJ1647. Residues forming the RxTxxxxD clamp are marked. The secondary structures of HMfA and HMfC are shown above and below the alignment, respectively. Residue numbering follows the HMfC sequence. The alignment was generated with Clustal Omega using default settings (65). **(B)** Thermal denaturation of wild-type HMfC, HMfCΔC, and HMfC mut-CTD monitored by CD over a temperature range from 20 °C to 90 °C. Melting is marked by loss of the alpha helical signature (Supplementary Figure S2). **(C)** θ_222_/θ_208_ ratios of each protein from 20 °C to 90 °C. A ratio >1 indicates coiled-coil interaction, while a ratio <0.9 is corresponds to isolated helices (Lau et al., 1984). **(D)** SEC-MALS analysis of wild-type HMfC, HMfC mut-CTD, and HMfCΔC. The table summarizes the experimentally determined and theoretical masses for all three proteins.

The atoms involved in protein-DNA contacts were identified as described in a previous study by van Heesch et al. (53). The bending angle of the DNA was computed by first converting the DNA base pairs into a rigid body model (54), which defines mean reference frames for each base pair. Then, after defining vectors through the origins of the mean reference frames of the G4-C40 base pair and T21-A23 (center) base pair, and the C39-G5 base pair and T21-A23 (center) base pair, the bending angle was computed as 180◦ minus the inverse cosine of the dot product of these vectors

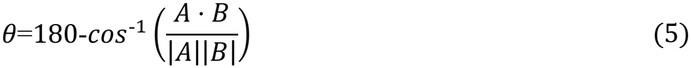

The MD data was plotted in Python with the Matplotlib package (40, 55).

### Cultivation of Methanothermus fervidus strain V24S

*Methanothermus fervidus* strain V24S^T^ was recultivated from the Bacteria Bank Regensburg (BBR) and cultured on MS medium (56), modified from Balch’s medium I (57). The medium was prepared using standard techniques for anaerobic cultivation (58). It was reduced with Na_2_S, the pH of the medium was adjusted to 6.5, and bottles (1000 mL containing 200 mL medium) were pressurized with H_2_/CO_2_ (80:20, v/v, 300 kPa) before autoclaving. Cultures were grown at 85 °C under constant shaking in the dark.

Cultures were inoculated to a cell density of 1**–**2 × 10^6^ cells per mL and samples (50 mL) were taken after 25 h (mid-logarithmic phase) and immediately centrifuged at 10,000 x g for 10 min at 4 °C. After removal of the supernatant, cell pellets were frozen in liquid nitrogen and stored at -70 °C until further use. All culturing experiments were performed in three biological replicates.

### Transcriptomics analysis

Eurofins extracted total RNA from *M. fervidus and* performed library preparation, quality control, and RNA sequencing following their standard protocols.

Transcriptomics datasets were uploaded and analyzed on the European Galaxy Server (usegalaxy.eu) (59) Raw sequencing reads were processed using fastp (60) for quality filtering and adapter trimming. Filtered reads were aligned to the *M. fervidus* reference genome using Bowtie 2 (61). Gene-level read counts were then obtained from the aligned sequence data using featureCounts (62). From these counts, we calculated the transcripts per million (TPM) as

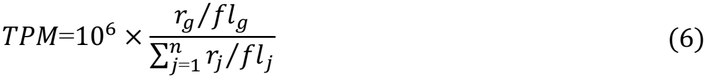

where *r*_g_ is the number of reads mapped to a gene, *fl*_g_ is the feature length, and 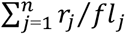 is the sum of all length-normalized reads in the sample.

A rank-expression plot was generated in Python using the Matplotlib package (40, 55).

### Protein extraction, trypsin digestion, mass spectrometry, and proteomics analysis

*M. fervidus* cell pellets were resuspended in 50 µL PBS, 5 units of benzonase (Benzonase® Nuclease, Merck) were added and samples were mixed. Then, 1 µL 10% SDS was added, and samples were incubated for 5 min on ice followed by the addition of 5 µL 10% SDS and incubation on ice for 5 min. Then, 20 µL of ST buffer (5% SDS, 100 mM Tris-HCl pH 7.6) was added and samples were incubated at 95 °C for 5 min. Subsequently, 100 µL of ST buffer was added and samples were probe sonicated (20 times for 6 s, with 20 s intervals on ice, 20% amplitude). Following centrifugation (15.000 rpm for 2 min) supernatants were collected and the protein concentration was determined (Pierce BCA protein assay, Thermo Fisher Scientific). 100 µg of protein in 100 µL (volume adjusted with ST buffer) was used for subsequent reduction, alkylation, methanol-chloroform precipitation and overnight tryptic digestion (10 µg) at 37 °C, as described previously (63). Following digestion, the supernatant was diluted with 0.1% FA and peptides were purified by solid-phase extraction (Oasis HLB, Waters) using 35% acetonitrile in 0.1% FA to elute the peptides. The eluate was freeze dried.

Samples were dissolved in water/formic acid (100/0.1 v/v) and subsequently analyzed by on-line C18 nanoHPLC MS/MS with a system consisting of a Vanquish Neo and an Orbitrap Astral mass spectrometer (Thermo). The Vanquish Neo was operated in trap and elute mode. Samples were injected onto a cartridge precolumn (300 µm × 5 mm, C18 PepMap, 5 um, 100 A) and eluted via a homemade analytical nano-HPLC column (21 cm × 75 µm; Reprosil-Pur C18-AQ 1.9 um, 120 A (Dr. Maisch, Ammerbuch, Germany). The gradient was run from 2% to 40% solvent B (20/80/0.1 water/acetonitrile/formic acid (FA) v/v) in 20 min. The nano-HPLC column was drawn to a tip of ∼10 µm and acted as the electrospray needle of the MS source. The mass spectrometer was operated in DIA mode at a resolution of 240,000 in MS1, a scan range of 380**–**980 Th at an AGC value of 500% and a maximum fill time of 3 ms. MS/MS was recorded at an HCD collision energy of 25%, with a 2 Th isolation window, and a maximum fill time of 5 ms at an AGC of 1000% and recording of the MS2 spectrum (150**–**2000 Th) in the Astral. A lock mass correction on the background ion m/z=202.0777 was used.

DIA raw data were processed with Spectronaut version 20.5 (Biognosys AG,Schlieren, Switzerland) using the built-in BGS Factory settings (default) workflow with standard settings. The UniProt *Methanothermus fervidus* database was used (UP000002315, 1283 entries). Acetyl (on the protein N-terminus), and oxidation on methionine were set as dynamic modifications. Carbamidomethyl on cysteine was set a fixed modification. Trypsin was selected as enzyme and two missed cleavages were allowed. FDR was set to 1%. Quantification was done at the MS2 level.

Only proteins that contained MS2 Quantity and IBAQ values for all three replicates were used in figures and analyses. To identify significant changes in abundance, a Welch’s t-test (two-tailed t-test, unequal variances) was performed on log2 transformed MS2 Quantity values. False discovery rates (FDRs) were calculated with the Benjamini-Hochberg procedure. Changes in abundance with an FDR < 0.05 and a fold-change larger than 1.5 were considered significant.

## Results

In our recent survey of prokaryotic histones (17), we identified a novel non-canonical histone HMfC as a third histone in *Methanothermus fervidus*, alongside the well-characterized nucleosomal histones HMfA and HMfB. AlphaFold predictions suggested that HMfC would form tetramers, and preliminary bridging experiments showed that it can bridge DNA duplexes. In this work, we provide an in-depth biochemical and structural characterization of the DNA binding properties of this non-canonical histone and characterize its *in vivo* expression levels in *M. fervidus*.

### HMfC is a tetrameric histone

Canonical archaeal histones typically consist of the core histone fold without extensions (8). By comparison, HMfC carries an additional C-terminal α-helix characteristic of the coiled-coil histone family. To assess the relationship between HMfC and other archaeal histones, we performed a multiple sequence alignment (MSA) (Figure 1A). HMfC shows limited sequence similarity to the other archaeal histones, including the DNA-bridging histone MJ1647. Despite this limited sequence similarity, the proposed MJ1647 tetramer resembles HMfC in its overall architecture, with two histone-fold dimers positioned at opposite ends of the assembly (24). The alignment also shows that HMfC lacks the conserved RxTxxxxD motif found in canonical histones, which contains residues that structures the L2 loop and is known to be involved in DNA interactions (17).

To explore the structural properties of HMfC, we expressed and purified the protein as described in Materials & Methods. To investigate the role of its C-terminal domain (CTD), we generated two mutants. In HMfCΔC, we deleted the entire CTD (residues 71 to 110). In HMfC mut-CTD, we replaced four conserved CTD residues implicated in salt bridge formation (R81, K90, D94, and E99) with alanine (17) (Supplementary Figure S1).

Circular dichroism (CD) spectra of wild-type HMfC and both CTD mutants showed the characteristic α-helical minima at 208 nm and 222 nm (Supplementary Figure S2). To assess thermal stability, we monitored unfolding by CD over a temperature range of 20–90 °C (Figure 1B). Wild-type HMfC had a melting temperature (T_m_) of 67.5 °C, whereas HMfC mut-CTD had a Tm of 60.5 °C. HMfCΔC unfolded gradually over a broad temperature range without a distinct melting transition. In addition to the 7 °C decrease in T_m_ for HMfC mut-CTD, analysis of the θ_222_/θ_208_ ratios (64) (Figure 1C) suggested that coiled-coil interactions are destabilized in this mutant.

To determine the oligomeric states of HMfC and its mutants, we used size exclusion chromatography coupled with multi-angle light scattering analysis (SEC-MALS) (Figure 1D). Wild-type HMfC (theoretical monomer MW: 13.2 kDa) eluted as a single peak with a measured molecular weight of approximately 59 kDa, corresponding to a tetramer. HMfCΔC (theoretical monomer MW: 8.6 kDa) was predominantly dimeric, with a measured molar mass of 16.5 kDa,, whereas HMfC mut-CTD (theoretical monomer MW: 13 kDa) retained a molar mass consistent with a tetramer. These results support a role for the CTD in HMfC tetramerization.

### HMfC crystal structure

To determine the structure of the HMfC tetramer, we performed crystallization trials that yielded well-diffracting crystals within one week. We solved the structure by molecular replacement at 2.15 Å, with two tetramers in the asymmetric unit. Superposition of the crystallographic tetramer on the AlphaFold model (Schwab et al., 2024, Evans et al., 2021; Jumper et al., 2021, Supplementary Figure S3A) yielded an all-atom RMSD of < 2.5 Å (Supplementary Figure S3B), supporting the predicted tetrameric arrangement.

Each HMfC subunit comprises an N-terminal histone-fold domain and a C-terminal alpha-helical segment (residues 82–102) that mediates the association of two HMfC dimers to form a tetramer (Figure 2A) (2). Coiled coils are bundles of at least two alpha helices. In their canonical form, they follow a heptad repeat pattern in which seven residues (positions *a–g*) span approximately two helical turns. Residues at positions *a* and *d* form the hydrophobic core of the bundle, which typically comprises alternating layers of *a* and *d* residues in parallel coiled coils. In the HMfC tetramer, the alpha helices of the two dimers are running in opposite directions, yielding an antiparallel coiled-coil topology. Residues at *a* positions in one dimer pack against *d* positions in the other, forming a core of mixed *a/d* layers (Figure 2B) (66–68).

**Figure 2.**
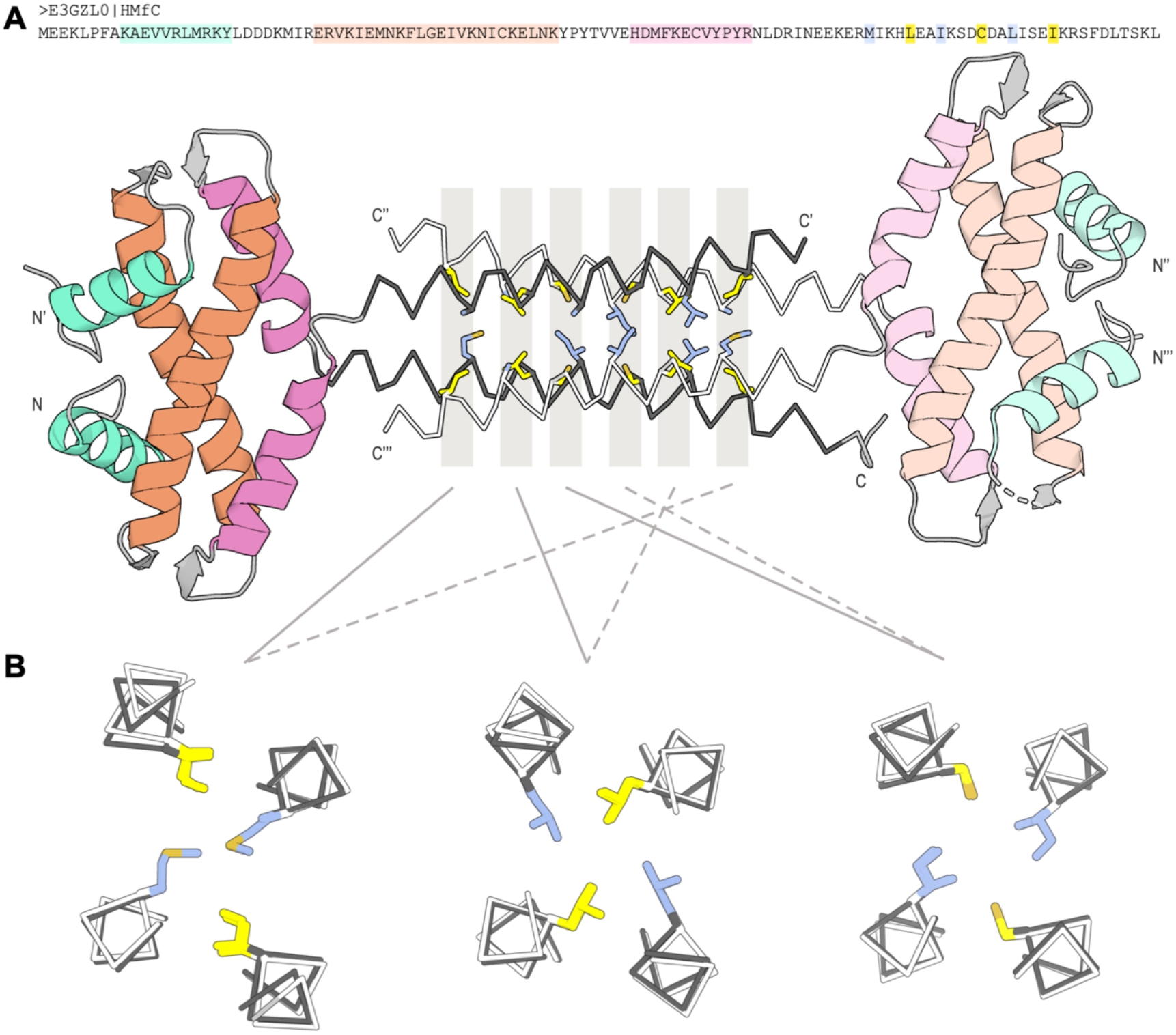
C-terminal α-helices of HMfC mediate tetramerization. **(A)** Amino acid sequence of HMfC (UniProt: E3GZL0) and crystal structure of the HMfC tetramer (PDB: 9TK4, chain E–H). The N-terminal histone-fold domain is depicted in cartoon representation, with the α1, α2, and α3 helices in cyan, orange, and pink, and the C-terminal coiled coil in ribbon representation. Residues at heptad positions *a* and *d* are highlighted in yellow and blue, respectively, in the sequence and underlaid in grey in the structure. In the antiparallel coiled coil, *a* residues of one dimer pack against *d* residues from the other, forming mixed *a/d* layers. **(B)** Superposition of the mixed *a/d* layers in the antiparallel four-helix bundle. Hydrophobic residues at the *a* and *d* positions are shown as yellow and blue sticks, respectively.

HMfC lacks the conserved arginine of the RD clamp that stabilizes loop 2 in canonical histones; instead, a proline occupies the equivalent position (3). Dimerization of the N-terminal histone fold domain is driven by extensive hydrophobic interactions between opposing α2 helices (V30, M34, F37, L38, I41, V42, I45, and L49), together with complementary contacts between residues in α1 and loop 1 of one monomer (E11, R14, D21, K24, M25, and R27) and residues in the N terminus and loop 2 of the partner monomer (P6, A8, N50, Y52, Y54, T55, V57, and E58) (Supplementary Fig. S3C). Notably, lysine, arginine, and threonine residues implicated in DNA binding within α1 helices and loops 1 and 2 are solvent exposed. This spatial arrangement indicates that the histone fold dimers at both ends of the HMfC tetramer exhibit DNA-binding capability, implying capacity for DNA bridging.

### HMfC binds and bridges DNA duplexes *in vitro*

To examine possible DNA binding of HMfC and determine the shortest DNA fragment bound by HMfC and HMfCΔC, we performed electrophoretic mobility shift assays (EMSA) using the GeneRuler Ultra Low Range Ladder as the substrate. For both proteins, a decrease in the intensity of the free 35-bp fragment indicated binding to this fragment (Figures 3A and 3B). Binding to a 35-bp fragment is consistent with DNA binding by a single histone-fold dimer (16, 69).

**Figure 3.**
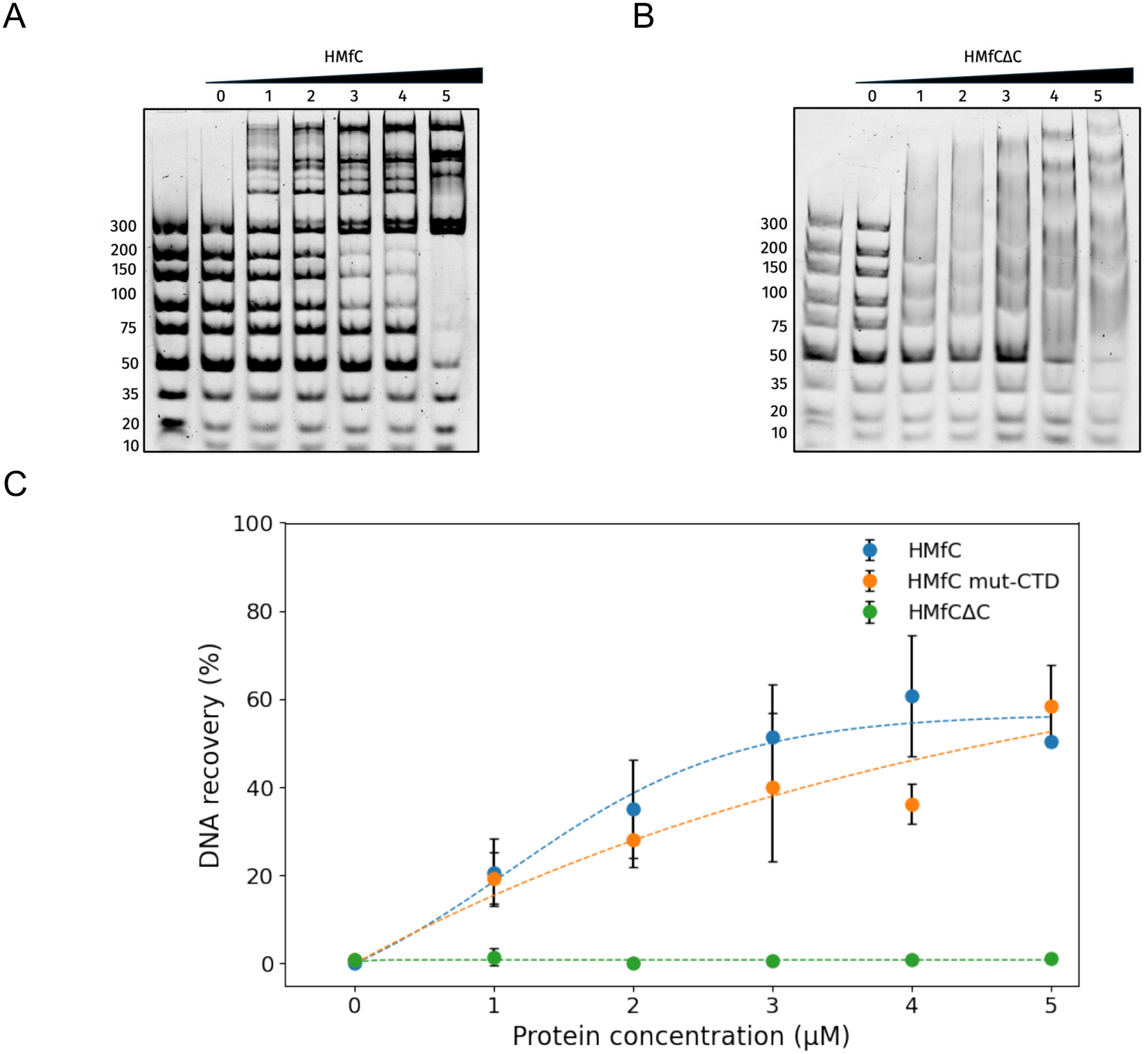
HMfC binds and bridges DNA *in vitro*. **(A, B)** EMSA with HMfC (A), and HMfCΔC (B) using the Generuler Ultra Low Range Ladder (Thermo Scientific). Binding was detectable for DNA fragments as short as 35 bp. Samples were run in a 10% polyacrylamide gel and the protein:DNA mass ratios are shown above the lanes. **(C)** DNA bridging assays with HMfC, HMfCΔC, and HMfC-mut CTD. The percentage of bridged DNA recovery is plotted as a function of protein concentration. Each point corresponds to the mean of triplicate experiments, and error bars represent standard deviation.

DNA-bridging proteins can form high-molecular-weight complexes even at relatively low protein concentration, producing pronounced band shifts in gel mobility assays (70, 71). HMfC produced pronounced mobility shifts, consistent with this behavior. The shift pattern of HMfCΔC was less well defined, which may reflect less stable protein-DNA interactions or the formation of multiple different types of complexes.

We assessed DNA-bridging by wild-type HMfC and both CTD mutants using an *in vitro* pulldown assay with ^32^P-labelled DNA (Figure 3C). HMfC promoted DNA bridging, consistent with our previous observations, and HMfC-mut CTD showed comparable activity. In contrast, deletion of the C-terminal extension abrogated detectable DNA bridging. Similar to the SEC MALS results, these findings support a model in which CTD-mediated tetramerization enables HMfC to bridge DNA.

### HMfC compacts DNA *in vitro*

The ability of HMfC to bridge DNA suggests a potential role in chromatin compaction and organization. We therefore used a combination of different biochemical and biophysical assays to examine how HMfC organizes DNA *in vitro*.

We first performed a micrococcal nuclease (MNase) digestion assay on a 685-bp DNA substrate to assess DNA protection patterns conferred to HMfC-bound DNA. Although cleavage protection was observed in the presence of HMfC (Figure 4A), the regular, repeating band pattern characteristic of nucleosomal histones, such as HMfB (16), was absent. In contrast, extensive cleavage (i.e. a lack of protection) was observed in the presence of HMfCΔC, similar to that seen with DNA-bending proteins such as HBb (20) (Figure 4B).

**Figure 4.**
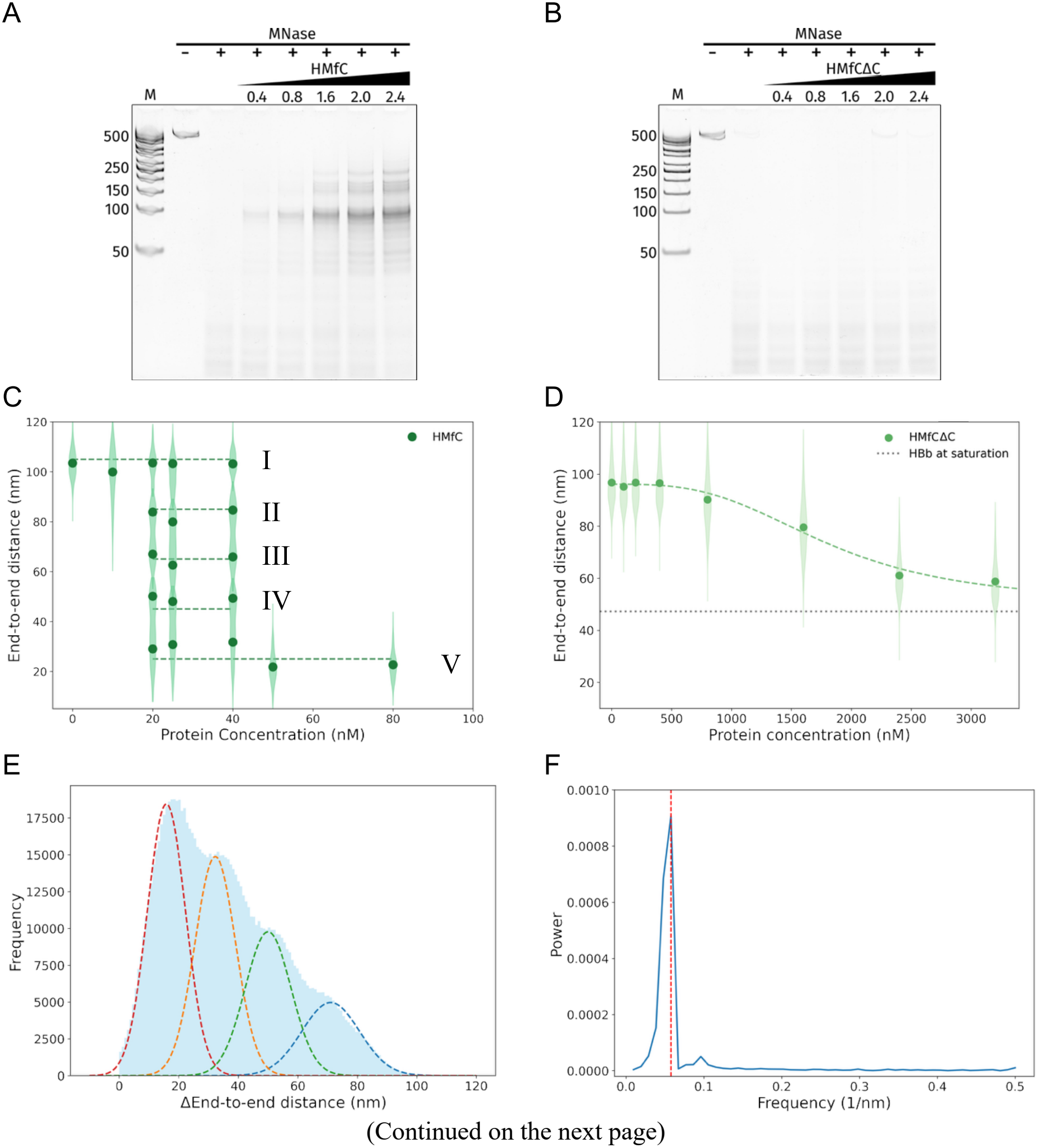
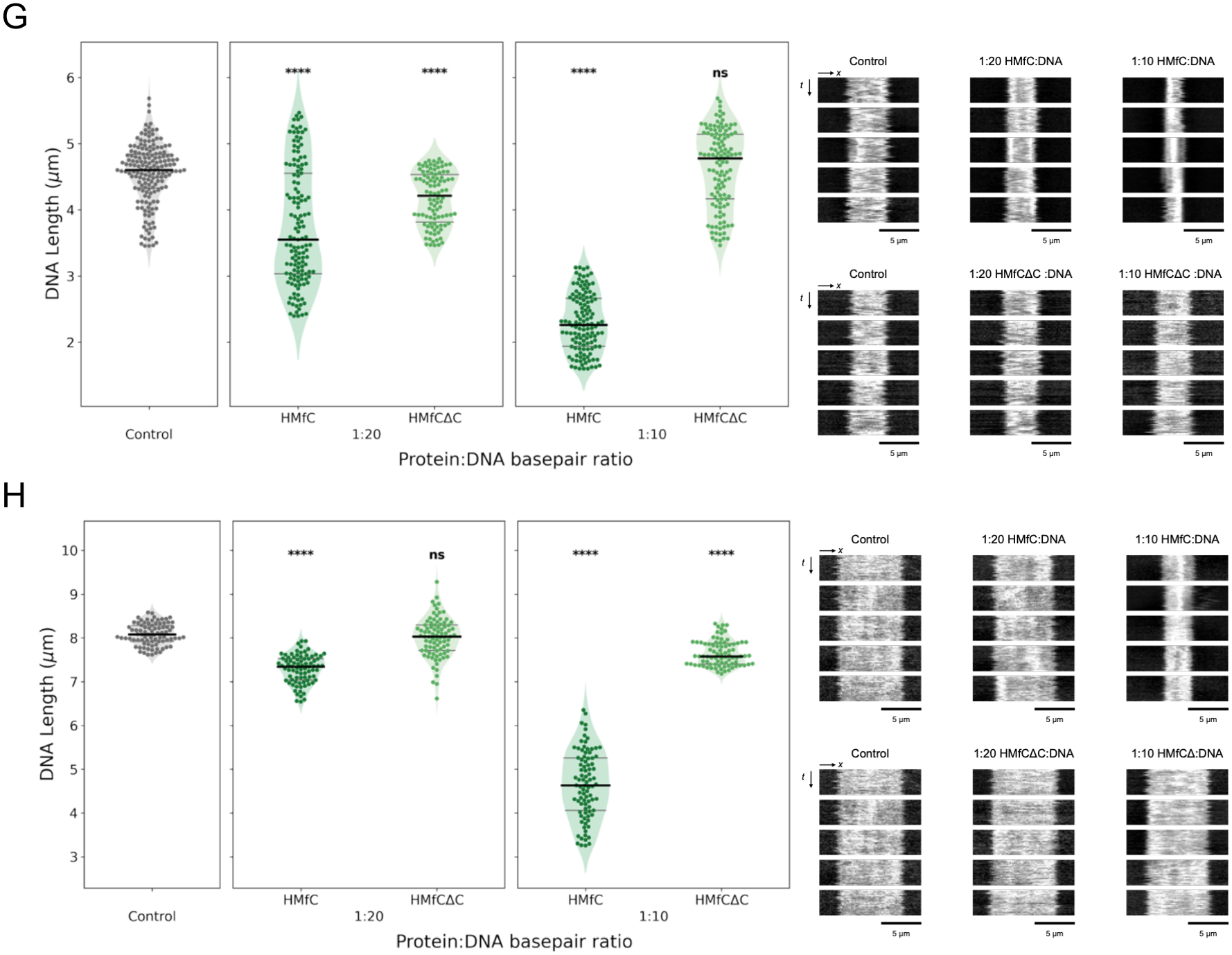
HMfC compacts DNA *in vitro*. **(A, B)** *In vitro* MNAse digestion assay for HMfC (A), and HMfCΔC (B) with the 685-bp DNA fragment. Samples were resolved in a 10% polyacrylamide gel. Increasing protein:DNA mass ratios are indicated above the lanes. **(C, D)** TPM experiments of HMfC (C), and HMfCΔC (D) with the 685-bp DNA fragment. End-to-end distances calculated from RMS (Supplementary Figure S5) are plotted against protein concentration. TPM data of HBb (Hu et al., 2024) are shown as reference. Each measurement was done in duplicate. Dashed lines are shown to guide the eye. **(E)** Histogram of pairwise differences of the end-to-end distance of the populations identified in C. A multiple Gaussian fit is shown, showing peaks at 15.9 ± 6.4, 32.3 ± 6.8 nm, 50.0 ± 7.7 nm, and 71.1 ± 9.7nm, **(F)** Fourier transform of (E), showing a peak at 1/0.0538 nm^-1^. **(G, H)** Nanochannel measurements of linear (G) and circular (H) DNA extensions during titration with HMfC and HMfCΔC. Representative kymographs are shown on the right, where x is DNA extension (in μm) and t is time. Statistical significance was assessed using paired two-tailed t-tests, comparing measurements in the presence and absence of the proteins. With HMfC, regions of higher fluorescence intensity in both linear and circular DNA indicate local compaction, which aligns with the DNA extensions measured in the nanochannels. With HMfCΔC, no compaction-induced higher intensity regions were observed.

To investigate possible DNA deformation induced by HMfC, we performed a ligase-mediated circularization assay using a 240-bp linear DNA fragment (Supplementary Figure S4). Following incubation with the protein, T4 ligase was added to promote end joining and the remaining linear DNA was digested with exonuclease V. We observed that titration with HMfCΔC promoted DNA circularization, indicating that the truncated protein can bend DNA sufficiently to bring the ends into proximity. Circularization was more substantial in the presence of wild-type HMfC, consistent with an additional contribution from DNA bridging.

We measured DNA compaction using tethered particle motion (TPM) on a 685-bp DNA substrate. TPM is a single-molecule technique that visualizes DNA-protein interactions in real time by tracking a polystyrene bead attached to the DNA substrate with a light microscope. Changes in DNA flexibility and contour length are inferred from fluctuations in the root-mean-square displacement (RMS) of the bead (Supplementary Figure S5). To obtain quantitative structural measurements, we derived the end-to-end distance (EED) from the RMS. The presence of HMfC leads to DNA compaction, as shown by the decrease in EED, reaching 21.8 ± 6.3 nm at saturation (Figure 4C). Notably, we detected discrete populations indicative of individual binding events, similar to the bridging histone MJ1647 (24). We measured the pairwise distances between these populations and derived a periodicity of 18.6 nm (Figures 4E and 4F) corresponding to around 60 bp of DNA. In comparison, titration with HMfCΔC led to a gradual decrease in EED, ultimately reaching a minimum EED of 58.7 ± 6.2 nm at saturation, comparable to the value reported for HBb (20), suggesting that the histone-fold domain of HMfC is sufficient to bend DNA.

To further characterize DNA bridging at the single-molecule level, we examined the interaction of HMfC and HMfCΔC with both linear and circular DNA substrates in a nanofluidic assay (Figure 4G-4H, Supplementary Table 3). For the 48.5 kb linear substrate, DNA alone showed a mean DNA extension of 4.6 ± 0.5 μm. HMfC clearly induced DNA compaction and at a protein:DNA base pair ratio of 1:20, we observed a reduction in mean DNA extension (3.8 ± 0.9 μm). Increasing the protein:DNA base pair ratio to 1:10 reduced the mean DNA extension to 2.3 ± 0.4 μm. Furthermore, kymographs of DNA incubated with wild-type HMfC showed distinct regions of elevated intensity, consistent with local compaction (72). In contrast, incubation with HMfCΔC resulted in minimal changes in DNA extension (4.2 ± 0.4 μm and 4.6 ± 0.6 μm respectively for protein:DNA base pair ratios of 1:20 and 1:10), and the fluorescence intensity remained uniform at all protein concentrations tested, as expected for uncompacted DNA. These observations suggest that HMfC-mediated bridging promotes DNA compaction, but HMfCΔC binding does not.

To investigate whether two DNA duplexes placed in proximity can facilitate DNA bridging and affect condensate formation, we tested the effect of HMfC on a 130 kb relaxed circular DNA substrate. Here, the DNA alone showed a mean DNA extension of 8.1 ± 0.3 μm. The presence of HMfC at protein:DNA base pair ratio of 1:20 showed a slight reduction in mean DNA length (7.3 ± 0.3 μm). Further increasing the protein:DNA base pair ratio to 1:10 resulted to a more substantial compaction of the circular DNA to 4.6 ± 0.8 μm, comparable to the compaction observed for linear DNA. Kymographs of circular DNA also showed regions with elevated fluorescence intensity that became pronounced at the higher HMfC concentrations, indicating local DNA compaction. With HMfCΔC, fluorescence intensities remained uniform, and DNA extension was similar to that DNA alone. These observations support a model in which wild-type HMfC promotes DNA compaction through DNA bridging. The limited DNA compaction effect of HMfCΔC also aligns with the lower DNA compaction observed in the TPM assay for the isolated HMfC histone-fold domain. In previous nanofluidic studies involving proteins like *Bacillus* s*ubtilis* Rok, a functional analog of H-NS, we observed, in addition to local DNA compaction, AT-selective binding of proteins along the DNA. This was possible since the λ-DNA used has an AT-rich half and a GC-rich half. In this study, we analyzed the kymographs (Figures 4G and 4H) and observed no indication of AT-selective binding for either HMfC or HMfCΔC (73, 74).

### Structural basis of HMfC binding

To further elucidate the interaction between HMfC and DNA, we performed two 500 ns molecular dynamics (MD) simulations (Figure 6 and Supplementary Figures S6 to S9). We used the crystal structure of the HMfC tetramer (PDB: 9TK4) as the starting structure. DNA was added to the starting structure by superimposing DNA-bound HMfB dimers (PDB: 5T5K (16) to the histone folds, resulting in two DNA molecules bent around each dimeric HMfC histone fold (Supplementary Figure S6). Across the two simulations, three of the four DNA molecules remained bent around their respective histone-fold dimers, with a mean bending angle of 63° ± 3.5° over 36 bp (Figures 6A to 6C). The fourth DNA molecule straightened early in the simulation as one end dissociated from HMfC. During the remainder of the simulation, the DNA did not rebind. The DNA bending angle of HMfC is smaller than for HMfB (84°) and the bacterial histone HBb (84° ± 3.4°) (20). This aligns with the size of steps observed in the TPM experiments with HMfC, as well as with the lower binding affinity and more modest bending observed with HMfCΔC compared to the wild type. The main contacts between HMfC and the DNA are residues K4, K9, E11, R14, R17, R27, and K31 (Figure 6D and Supplementary Figure S7 to S9). Of these, residues R14, R17, R27, and K31 are conserved among coiled-coil histones (17). Like HMfB and eukaryotic histones, one of the DNA-binding residues is a ’sprocket’ arginine (here R27) which inserts itself into the minor groove of the DNA. This is the only residue of HMfC that gets close to the nucleosides, suggesting that HMfC binds DNA nonspecifically.

**Figure 6.**
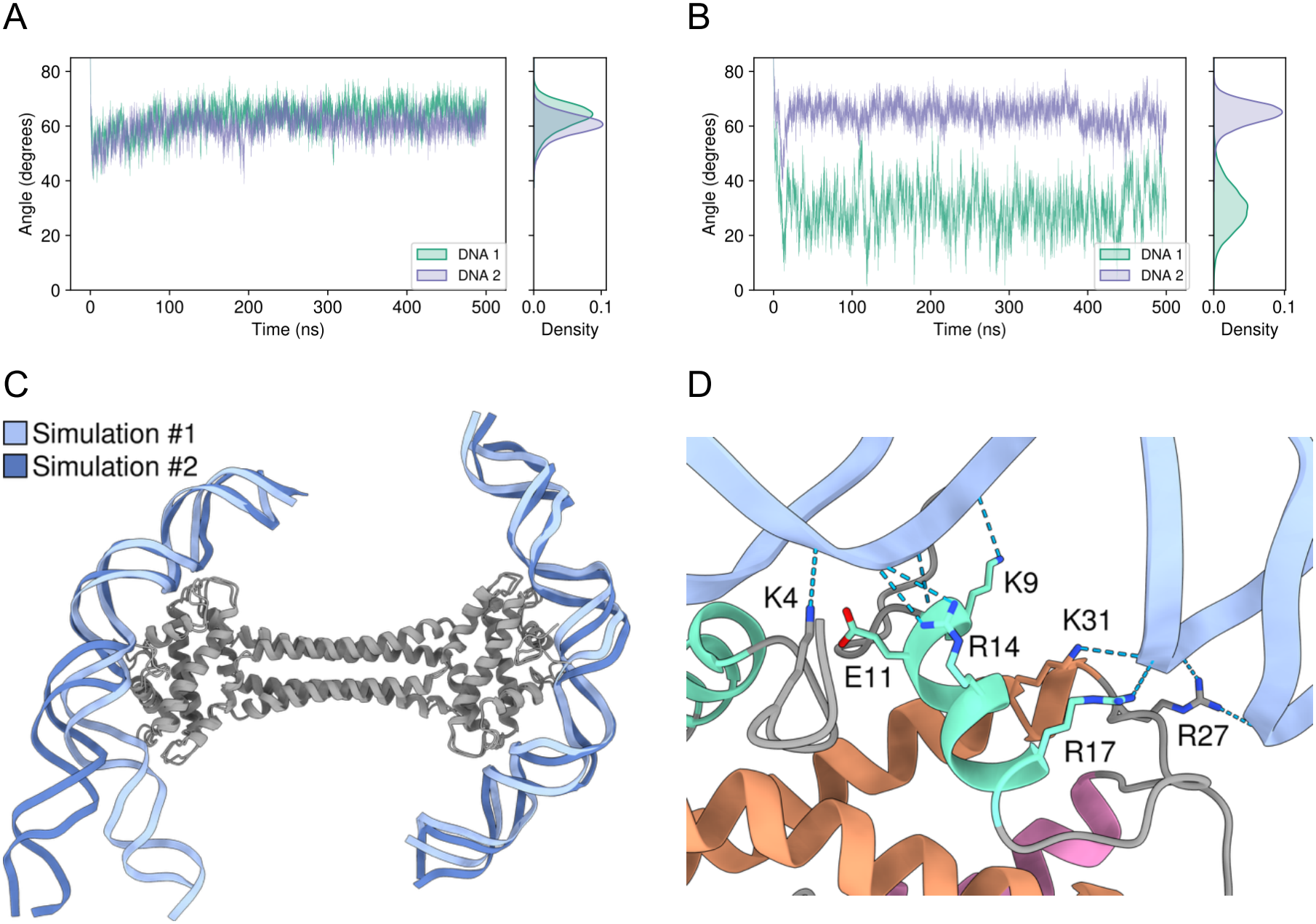
Molecular dynamics simulation of HMfC bound to DNA. (A, **B)** Bending angles of DNA molecules over time in molecular dynamics simulation #1 (A) and #2 (B). **(C)** Central structure of the most common cluster of both simulations. **(D)** Zoom-in on the structure of DNA-bound HMfC highlighting the residues that interact with DNA. The structure shown is the central structure of the most common cluster from simulation #1.

### HMfC is moderately expressed but not detectable at the protein level

To assess *hmfC* expression *in vivo*, we performed RNA-seq on three replicate cultures of *M. fervidus* strain V24 S harvested during mid-logarithmic growth. The canonical histone genes *hmfA* and *hmfB*, as well as the NAP *albA*, ranked among the top 20 most highly expressed genes. In contrast, *hmfC* was moderately expressed, with transcript levels approximately two orders of magnitude lower than for *hmfA* and *hmfB* (Figure 7A). Despite detectable transcription, HMfC was not detectable in the whole-cell proteomic analysis (Figure 7B), whereas HMfA, HMfB, and Alba were among the 30 most abundant proteins. Tryptic digestion and LC-MS/MS analysis of recombinant HMfC yielded detectable peptides, suggesting that HMfC may have been present below the detection limit in whole-cell extracts from mid-logarithmic *M. fervidus* cultures. In published proteome and transcriptome datasets from two other members of the class Methanobacteria, *Methanobrevibacter smithii* (75, 76) and *Methanothermobacter marburgensis* (77), CC histones were detected at the protein level, and the transcript abundance of their genes were comparable to that of *hmfC* in *M. fervidus* (Supplementary Figure S10).

**Figure 7.**
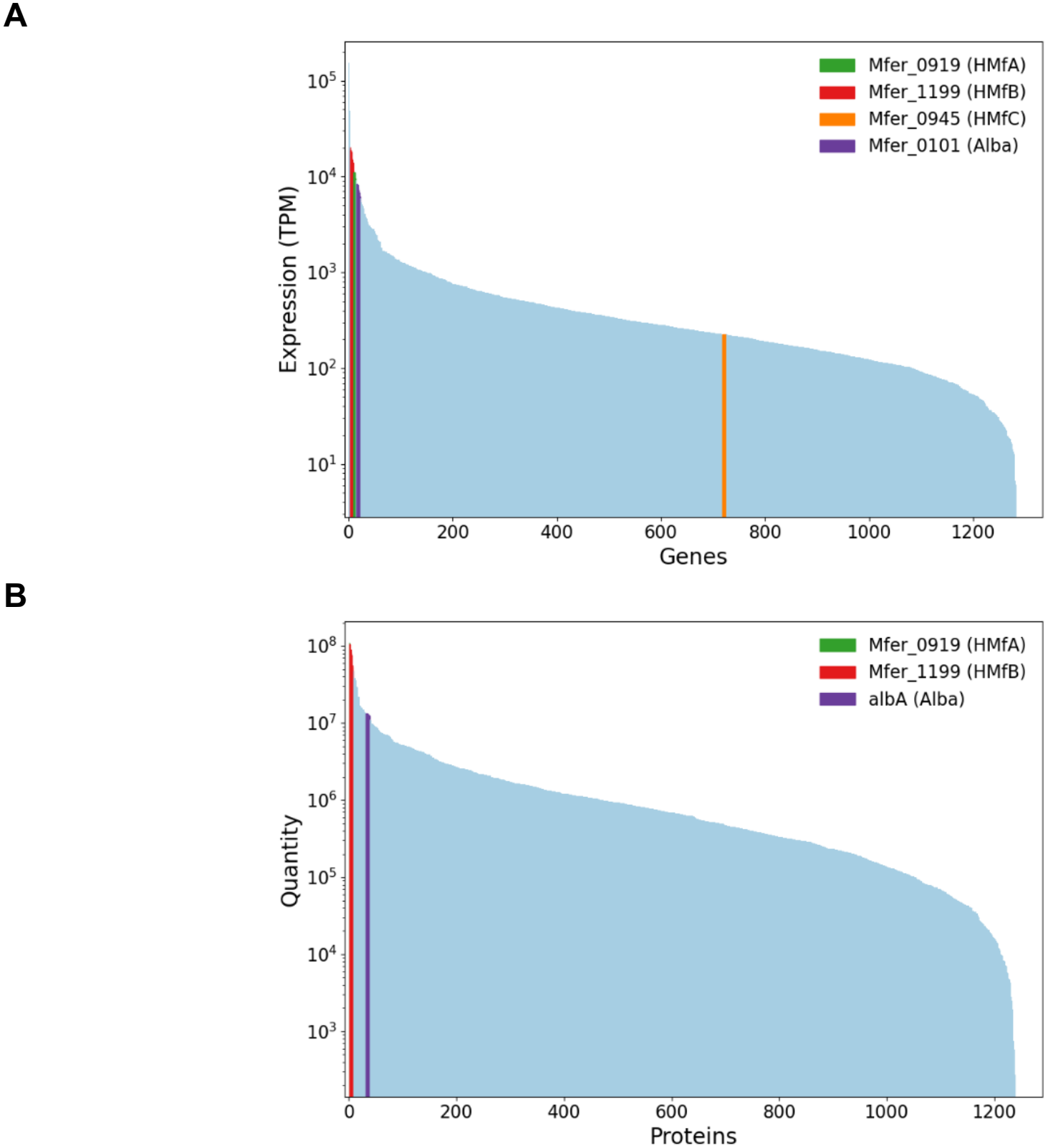
Comparison of transcript and protein abundance for HMfC, HMfA, HMfB, and Alba in *M. fervidus*. Rank-abundance plots showing transcript abundance **(A)** in transcripts per million (TPM), and (**B)** protein abundance in *M. fervidus* V24S. Transcripts and the corresponding proteins of canonical histones HMfA and HMfB (markers for the two proteins overlap), CC histone HMfC, and NAP Alba are highlighted. HMfC was not detectable in the whole-cell proteomic analysis.

## Discussion

Chromatin architectural proteins, including histones, contribute to genome compaction and chromatin dynamics (8, 14, 25, 78). Since the first archaeal histone was described (79), numerous histone variants have been identified and AlphaFold-based structure prediction has further expanded our ability to recognize divergent variants (17). While these variants share the conserved histone fold motif, certain variants have extensions that suggest regulatory roles (10) or novel functions (24). In this study, we characterized one such variant, HMfC from *M. fervidus*, using a combination of biochemical, biophysical, and computational methods to examine its structural features and possible role in archaeal genome organization. Our characterization of this member of the newly identified coiled-coil (CC) histone family shows how a C-terminal extension enables a histone-fold protein to bridge and compact DNA.

We solved the crystal structure of HMfC at 2.15 Å resolution. In addition to typical histone features, such as the characteristic handshake motif formed by helices that stabilize monomer-monomer interactions (6), the structure revealed a stable tetramer, supporting our previous AlphaFold prediction (17). Tetramer formation is mediated by the C-terminal helices of the four subunits, which forms an antiparallel coiled coil in which residues from opposing dimers pack together to create a hydrophobic core.

Despite their sequence divergence, HMfC and the bridging histone MJ1647 both depend on their C-terminal extension for tetramer formation (24). The arrangement observed in the HMfC crystal structure resembles that proposed for MJ1647, with a histone-fold dimer at each end of the tetramer. However, the tetramer formation mechanism differs significantly between the two proteins. While MJ1647 forms tetramers through salt bridges, HMfC tetramers are stabilized by hydrophobic interactions. The precise arrangement of the C-terminal extensions in the MJ1647 tetramer remains to be established experimentally.

HMfC lacks conserved residues at the dimer-dimer interface that facilitate the assembly of canonical histones into hypernucleosomes. In HMfC, the C-terminal extension provides the interface between the two dimers. Accordingly, the truncation variant HMfCΔC can only form dimers. HMfCΔC can still bind DNA, as it corresponds to a single-histone fold dimer with largely conserved DNA-interacting residues.

HMfC has a somewhat different DNA-binding interface compared to canonical histones. Although several residues involved in interactions with the DNA backbone are conserved, HMfC lacks the conserved arginine in the RxTxxxxD motif that stabilizes loop 2 in canonical histones (Figures 1 and 6). A proline instead occupies the position. This substitution may influence the geometry of the protein-DNA interface, and consistent with this, our molecular dynamics simulations demonstrate that HMfC induces an average DNA bending angle of 63°, shallower than the 84° DNA bending angle induced by both the wrapping histone HMfB and the bending histone HBb (20). This shallower deformation is less than what is needed for the tight wrapping observed in superhelical nucleosomes (80). Whether the absence of the RD-clamp arginine contributes to this difference will require mutational and comparative structural analyses.

Using *in vitro* DNA bridging assays, we showed that HMfC can bridge DNA duplexes and that efficient bridging requires the C-terminal extension. In single-molecule nanochannel experiments, the localized high-intensity sites observed in kymographs are consistent with HMfC-mediated compaction arising through DNA bridging interactions, potentially leading to bridging-induced phase separation. (72, 81). The current experiments, however, do not establish yet whether this phenomenon occurs. The nanochannel experiments also suggested that there is no distinct AT-selectivity in the binding of HfMC to DNA.

In the TPM experiments, we observed that HMfC induces stepwise DNA compaction, a characteristic shared with the bridging histone Mj1647 (24), wherein protein-DNA binding induces discrete changes in DNA conformation. This formation of discrete populations in TPM experiments have also been observed, although to a lesser extent, for other DNA-bridging proteins, such as H-NS (82) and Rok (83). By comparison, HMfCΔC produced a gradual decrease in end-to-end distance, and the DNA remained more extended at saturation.

The MNase digestion experiments further showed that HMfC organizes DNA in a distinct manner. Although HMfC protected DNA from digestion, we did not observe the regular ∼30-bp increments in protected fragment length characteristic of canonical archaeal histones (16) nor the ∼60-bp increments reported for the bridging histone Mj1647 where protected fragments near 70 bp and 130 bp were observed (24). Instead, HMfC yielded a smeared profile with some distinct bands, resembling the profiles observed for some non-wrapping NAPs (84). Together with the bridging and TPM experiments, these observations show that HMfC organizes mediating contacts between different DNA duplexes, rather than through regular wrapping characteristic of nucleosomal histones. Whereas this may occur very locally *in cis*, as suggested by the TPM observations, the clustered action of these proteins in condensates observed in the nanochannel experiments, is indicative of longer-distance interactions *in trans*.

The comparison between HMfC and Mj1647 illustrates how distinct histone extensions can support similar functions. In both cases, the C-terminal extension facilitates tetramerization and enables DNA bridging, inducing stepwise DNA compaction. The occurrence of DNA bridging in these distinct archaeal histones suggests that it may represent a recurring strategy for localized genome organization and regulation, and that both HMfC and Mj1647 are likely products of independent gain-of-function events involving C-terminal extensions.

The *hmfC* gene was expressed at a moderate level in *M. fervidus*, ranking among the top 58% of expressed genes. This is comparable to CC histones in *Methenobrevibacter smithii,* which are reported to rank with the top 53% of expressed genes (17). While canonical histones are typically expressed at high levels to ensure global genome coverage (4), the moderate expression levels of HMfC, as well as the CC histone of *M. smithii,* are suggestive of a role as a localized chromatin organizer, transcription regulator, or in establishing chromosomal domains. Although, unexpectedly, HMfC was not detectable at the protein level in *M. fervidus*, CC histones could be detected in other species of *Methanobacteria*, suggesting that these proteins are present *in vivo,* but perhaps subject to species-specific or condition-specific post-transcriptional regulation that is yet to be determined. Of note, an Alba1 homologue is also present in each of the examined *Methanobacteria*. Given the DNA-bridging and RNA-binding activities of Alba proteins (28, 85) (86, 87), it would be of interest to determine whether Alba and CC histones act at common loci.

Binding of HMfC across the *M. fervidus* genome could not be specifically addressed in this study. Determining the genomic localization and occupancy of CC-histones using ChIP-Seq or pulldown assays, relative to canonical histones or other nucleoid-associated proteins will therefore be important for understanding the role of these non-canonical histone proteins in chromatin organization or regulation. For HMfC, such studies require establishing growth conditions under which HMfC is present at the protein level. This is, however, beyond the scope of this work. *In vivo* localization might be (additionally) driven by interaction partners (e.g. other non-histone chromatin proteins or the transcription machinery). Canonical histones could also be potential interaction partners, Although HMfC lacks the conserved dimer-dimer interaction residues found in nucleosomal histones, it retains the handshake motif, making heterodimerization through the histone fold structurally possible, but multimerization is unlikely. Previous experiments with the bridging histone Mj1647, however, showed lack of interaction with canonical histone A3 (24). Alternatively, HMfC and canonical histones may operate in separate domains, analogous to the functional partitioning observed between histones and the NAP TrmBL2 in *Thermococcus kodakarensis* (88). As a bridging protein, HMfC can in principle act as a topological barrier and contribute to domain segregation (89).

In summary, the C-terminal extension of HMfC forms an antiparallel coiled coil that joins two DNA-binding dimers. The isolated histone-fold dimer retains DNA-binding activity, whereas efficient bridging requires the C-terminal extension. These findings show how an extension of the conserved histone fold enables HMfC to organize DNA by bridging a separate duplex.

## Acknowledgments

We are grateful to the staff of Beamline ID23-1 at the European Synchrotron Radiation Facility (ESRF, Grenoble, France) for excellent technical support. We thank Reinhard Albrecht for assistance with crystallization and crystallographic data collection, Mikel Martinez-Goikoetxea for discussions, Andrei Lupas for continuous support.

We thank Lena Kampf for technical assistance in culturing *Methanothermus fervidus*.

The ALICE HPC cluster at Leiden University is kindly acknowledged for providing the infrastructure necessary to perform many of the computations described in this article.

UCSF ChimeraX is kindly acknowledged for the molecular graphics and analyses in this article.

The Europenan Galaxy Server, managed by the Freiburg Galaxy Team, University of Freiburg (Germany), funded by the German Federal Ministry of Education and Research BMFTR grant 031 A538A de.NBI-RBC and the Ministry of Science, Research and the Arts Baden-Württemberg (MWK) within the framework of LIBIS/de.NBI Freiburg, is kindly acknowledged for providing the infrastructure for transcriptomics analysis.

## Author contributions

Marc Kenneth Cajili: Writing – original draft, Conceptualization, Visualization, Investigation, Methodology, Formal analysis

Samuel Schwab: Writing – review & editing, Investigation, Visualization, Methodology

Yimin Hu: Writing – review & editing, Investigation, Visualization, Methodology

Sriram KK: Writing – review & editing, Investigation, Visualization, Methodology

Robert Reichelt: Writing – review & editing, Investigation, Methodology

Paul J. Hensbergen: Writing – review & editing, Investigation, Methodology

Peter van Veelen: Writing – review & editing, Investigation, Methodology

Dina Grohmann: Writing – review & editing, Investigation, Methodology

Marcus D. Hartmann: Writing – review & editing, Investigation, Methodology

Fredrik Westerlund: Writing – review & editing, Supervision

Vikram Alva: Writing – review & editing, Supervision

Birte Hernandez Alvarez: Writing – review & editing, Supervision

Remus T. Dame: Writing – review & editing, Conceptualization, Supervision, Funding acquisition

## Data availability

X-ray structural data have been deposited in the PDB database with accession number 9TK4.

All other data underlying this article are available in the 4TU.ResearchData repository with the DOI: https://doi.org/10.4121/152e3b0a-e44e-4717-a093-bf50687a283d

The mass spectrometry proteomics data have been deposited to the Proteome Xchange Consortium via the PRIDE partner repository with the dataset identifier: XXXXXXXXX

The RNA-seq data is available at NCBI GEO with the accession number XXXXXXXXX.

Previously published data that were reanalyzed to support the results in this study are available as indicated in the referenced publications.

Any additional information required to reanalyze the data reported in this paper is available from the lead contact upon request.

## References

1. Schwab, S., Hu, Y., Alvarez, B.H., et al. (2025) Histone-mediated chromatin organization in prokaryotes and viruses. Trends Biochem. Sci, 50, 695–706.

2. Arents, G. and Moudrianakis, E.N. (1995) The histone fold: a ubiquitous architectural motif utilized in DNA compaction and protein dimerization. Proc. Natl. Acad. Sci. U.S.A., **92**, 11170–11174.

3. Alva, V. and Lupas, A.N. (2019) Histones predate the split between bacteria and archaea. Bioinformatics, 35, 2349–2353.

4. Stevens, K.M., Swadling, J.B., Hocher, A., et al. (2020) Histone variants in archaea and the evolution of combinatorial chromatin complexity. Proc. Natl. Acad. Sci. U. S. A., 117, 33384–33395.

5. Kornberg, R.D. (1974) Chromatin Structure: A Repeating Unit of Histones and DNA. Science, 184, 868–871.

6. Luger, K., Mader, A.W., Richmond, R.K., et al. (1997) Crystal structure of the nucleosome core particle at 2.8 A resolution. Nature, 389, 251–60.

7. Luger, K. and Richmond, T.J. (1998) The histone tails of the nucleosome. Current Opinion in Genetics & Development, 8, 140–146.

8. Henneman, B., van Emmerik, C., van Ingen, H., et al. (2018) Structure and function of archaeal histones. PLoS Genet., 14, e1007582.

9. Ranawat, H.M., Cajili, M.K., Lopez-Barbosa, N., et al. (2025) Cryo-EM reveals open and closed Asgard chromatin assemblies. Molecular Cell, 85, 4152–4165.e5.

10. Van Hooff, J.J.E. and Dame, R.T. (2026) Chromatin organization in Asgard archaea: histones, SMC complexes, and the archaeal roots of eukaryotic chromatin. Trends in Genetics, 42, 498–509.

11. Spang, A., Eme, L., Saw, J.H., et al. (2018) Asgard archaea are the closest prokaryotic relatives of eukaryotes. PLoS Genet, 14, e1007080.

12. Pereira, S.L., Grayling, R.A., Lurz, R., et al. (1997) Archaeal nucleosomes. Proc. Natl. Acad. Sci. U. S. A., 94, 12633–12637.

13. Maruyama, H., Harwood, J.C., Moore, K.M., et al. (2013) An alternative beads-on-a-string chromatin architecture in Thermococcus kodakarensis. EMBO Rep., 14, 711–717.

14. Henneman, B. and Dame, R.T. (2015) Archaeal histones: dynamic and versatile genome architects. AIMS Microbiology, 1, 72–81.

15. Henneman, B., Brouwer, T.B., Erkelens, A.M., et al. (2021) Mechanical and structural properties of archaeal hypernucleosomes. Nucleic Acids Res., 49, 4338–4349.

16. Mattiroli, F., Bhattacharyya, S., Dyer, P.N., et al. (2017) Structure of histone-based chromatin in Archaea. Science, 357, 609–612.

17. Schwab, S., Hu, Y., Van Erp, B., et al. (2024) Histones and histone variant families in prokaryotes. Nat Commun, 15.

18. Schwab, S., Olsthoorn, M., Jansen, T., et al. (2026) ProHistoneDB: A database of prokaryotic and viral histones. Journal of Molecular Biology, 438, 169644.

19. Alva, V., Ammelburg, M., Söding, J., et al. (2007) On the origin of the histone fold. BMC Struct Biol, 7, 17.

20. Hu, Y., Schwab, S., Deiss, S., et al. (2024) Bacterial histone HBb from Bdellovibrio bacteriovorus compacts DNA by bending. Nucleic Acids Res., 52, 8193–8204.

21. Hu, Y., Schwab, S., Qiu, K., et al. (2025) DNA Wrapping by a tetrameric bacterial histone. Nat Commun, 16, 11108.

22. Hocher, A. and Warnecke, T. (2024) Nucleosomes at the Dawn of Eukaryotes. Genome Biology and Evolution, 16, evae029.

23. Schwab, S., Hu, Y., Yamamoto, S., et al. (2025) Archaeal histone HTkC hypercompacts DNA. bioRxiv, 2025.12.06.692711.

24. Ofer, S., Blombach, F., Erkelens, A.M., et al. (2023) DNA-bridging by an archaeal histone variant via a unique tetramerisation interface. *Commun*. Biol., 6, 968.

25. Luijsterburg, M.S., White, M.F., van Driel, R., et al. (2008) The major architects of chromatin: architectural proteins in bacteria, archaea and eukaryotes. Crit. Rev. Biochem. Mol. Biol., 43, 393–418.

26. Van Der Valk, R.A., Vreede, J., Crémazy, F., et al. (2014) Genomic Looping: A Key Principle of Chromatin Organization. Microb Physiol, 24, 344–359.

27. Lurz, R., Grote, M., Dijk, J., et al. (1986) Electron microscopic study of DNA complexes with proteins from the Archaebacterium *Sulfolobus acidocaldarius*. The EMBO Journal, 5, 3715– 3721.

28. Laurens, N., Driessen, R.P.C., Heller, I., et al. (2012) Alba shapes the archaeal genome using a delicate balance of bridging and stiffening the DNA. Nat Commun, 3, 1328.

29. Erkelens, A.M., van Erp, B., Meijer, W.J.J., et al. (2025) Rok from B. subtilis: Bridging genome structure and transcription regulation. Mol Microbiol, 123, 109–123.

30. Schwab, S. and Dame, R.T. (2025) Identification, characterization and classification of prokaryotic nucleoid-associated proteins. Mol Microbiol, 123, 206–217.

31. Dame, R.T., Wyman, C. and Goosen, N. (2000) H-NS mediated compaction of DNA visualised by atomic force microscopy. Nucleic Acids Res, 28, 3504–3510.

32. Kabsch, W. (2010) XDS. Acta Crystallogr D Biol Crystallogr, 66, 125–132.

33. Vagin, A. and Teplyakov, A. (2010) Molecular replacement with *MOLREP*. Acta Crystallogr D Biol Crystallogr, 66, 22–25.

34. Evans, R., O’Neill, M., Pritzel, A., et al. (2021) Protein complex prediction with AlphaFold-Multimer. bioRxiv, 2021.10.04.463034.

35. Jumper, J., Evans, R., Pritzel, A., et al. (2021) Highly accurate protein structure prediction with AlphaFold. Nature, 596, 583–589.

36. Emsley, P. and Cowtan, K. (2004) *Coot* : model-building tools for molecular graphics. Acta Crystallogr D Biol Crystallogr, 60, 2126–2132.

37. Murshudov, G.N., Skubák, P., Lebedev, A.A., et al. (2011) *REFMAC* 5 for the refinement of macromolecular crystal structures. Acta Crystallogr D Biol Crystallogr, 67, 355–367.

38. van der Valk, R.A., van Erp, B., Qin, L., et al. (2024) Quantitative Determination of DNA Bridging Efficiency of Chromatin Proteins. In Dame,R.T. (ed), Methods Mol. Biol. Humana, New York, Vol. 2819, pp. 443–454.

39. Henneman, B., Erkelens, A.M., Heinsman, J., et al. (2024) Quantitation of DNA Binding Affinity Using Tethered Particle Motion. In Dame,R.T. (ed), Methods Mol. Biol. Humana, New York, Vol. 2819, pp. 497–518.

40. Hunter, J.D. (2007) Matplotlib: A 2D Graphics Environment. Comput. Sci. Eng., 9, 90–95.

41. Kk, S., Lin, Y.-L., Sewunet, T., et al. (2021) A Parallelized Nanofluidic Device for High-Throughput Optical DNA Mapping of Bacterial Plasmids. Micromachines, 12, 1234.

42. Kk, S., Persson, F., Fritzsche, J., et al. (2024) Fluorescence Microscopy of Nanochannel-Confined DNA. In Heller, I., Dulin, D., Peterman, E.J.G. (eds), Single Molecule Analysis, Methods in Molecular Biology. Springer US, New York, NY, Vol. 2694, pp. 175–202.

43. Öz, R., Kk, S. and Westerlund, F. (2019) A nanofluidic device for real-time visualization of DNA-protein interactions on the single DNA molecule level. Nanoscale, 11, 2071–2078.

44. Frykholm, K., Müller, V., Kk, S., et al. (2022) DNA in nanochannels: theory and applications. Quart. Rev. Biophys., 55, e12.

45. Abraham, M.J., Murtola, T., Schulz, R., et al. (2015) GROMACS: High performance molecular simulations through multi-level parallelism from laptops to supercomputers. SoftwareX, **1–2**, 19–25.

46. Ivani, I., Dans, P.D., Noy, A., et al. (2016) Parmbsc1: a refined force field for DNA simulations. Nat Methods, 13, 55–58.

47. Maier, J.A., Martinez, C., Kasavajhala, K., et al. (2015) ff14SB: Improving the Accuracy of Protein Side Chain and Backbone Parameters from ff99SB. J. Chem. Theory Comput., 11, 3696– 3713.

48. Jorgensen, W.L., Chandrasekhar, J., Madura, J.D., et al. (1983) Comparison of simple potential functions for simulating liquid water. The Journal of Chemical Physics, 79, 926–935.

49. Bussi, G., Zykova-Timan, T. and Parrinello, M. (2009) Isothermal-isobaric molecular dynamics using stochastic velocity rescaling. The Journal of Chemical Physics, 130, 074101.

50. Parrinello, M. and Rahman, A. (1981) Polymorphic transitions in single crystals: A new molecular dynamics method. Journal of Applied Physics, 52, 7182–7190.

51. Hess, B., Bekker, H., Berendsen, H.J.C., et al. (1997) LINCS: A linear constraint solver for molecular simulations. J. Comput. Chem., 18, 1463–1472.

52. Scott, W.R.P., Hünenberger, P.H., Tironi, I.G., et al. (1999) The GROMOS Biomolecular Simulation Program Package. J. Phys. Chem. A, 103, 3596–3607.

53. van Heesch, T., Bolhuis, P.G. and Vreede, J. (2023) Decoding dissociation of sequence-specific protein–DNA complexes with non-equilibrium simulations. Nucleic Acids Research, 51, 12150–12160.

54. Lavery, R., Moakher, M., Maddocks, J.H., et al. (2009) Conformational analysis of nucleic acids revisited: Curves+. Nucleic Acids Research, 37, 5917–5929.

55. Rossum, G. van and Drake, F.L. (2010) Python 3 reference manual Release 3.0.1 [Repr.]. Python Software Foundation, Hampton, NH.

56. Dengler, L., Meier, J., Grünberger, F., et al. (2022) Methanofollis propanolicus sp. nov., a novel archaeal isolate from a Costa Rican oil well that uses propanol for methane production. Arch Microbiol, 204, 554.

57. Balch, W.E., Fox, G.E., Magrum, L.J., et al. (1979) Methanogens: reevaluation of a unique biological group. Microbiol Rev, 43, 260–296.

58. Balch, W.E. and Wolfe, R.S. (1976) New approach to the cultivation of methanogenic bacteria: 2-mercaptoethanesulfonic acid (HS-CoM)-dependent growth of Methanobacterium ruminantium in a pressureized atmosphere. Appl Environ Microbiol, 32, 781–791.

59. The Galaxy Community, Afgan, E., Amoukou, N., et al. (2026) Galaxy for accessible, reproducible, and collaborative data analyses: 2026 update. Nucleic Acids Research, 54, W105–W116.

60. Chen, S., Zhou, Y., Chen, Y., et al. (2018) fastp: an ultra-fast all-in-one FASTQ preprocessor.Bioinformatics, 34, i884–i890.

61. Langmead, B. and Salzberg, S.L. (2012) Fast gapped-read alignment with Bowtie 2. Nat Methods, 9, 357–359.

62. Liao, Y., Smyth, G.K. and Shi, W. (2014) featureCounts: an efficient general purpose program for assigning sequence reads to genomic features. Bioinformatics, 30, 923–930.

63. Paulo, J.A. and Gygi, S.P. (2017) Nicotine-induced protein expression profiling reveals mutually altered proteins across four human cell lines. Proteomics, 17, 1600319.

64. Lau, S.Y., Taneja, A.K. and Hodges, R.S. (1984) Synthesis of a model protein of defined secondary and quaternary structure. Effect of chain length on the stabilization and formation of two-stranded alpha-helical coiled-coils. Journal of Biological Chemistry, 259, 13253–13261.

65. Sievers, F. and Higgins, D.G. (2018) Clustal Omega for making accurate alignments of many protein sequences. Protein Science, 27, 135–145.

66. Crick, F.H.C. (1953) The packing of α-helices: simple coiled-coils. Acta Cryst, 6, 689–697.

67. Lupas, A. (1996) Coiled coils: new structures and new functions. Trends Biochem Sci, 21, 375– 382.

68. Lupas, A.N. and Gruber, M. (2005) The structure of alpha-helical coiled coils. Adv Protein Chem, 70, 37–78.

69. Decanniere, K., Babu, A.M., Sandman, K., et al. (2000) Crystal structures of recombinant histones HMfA and HMfB from the hyperthermophilic archaeon Methanothermus fervidus. Journal of Molecular Biology, 303, 35–47.

70. Boudreau, B.A., Hron, D.R., Qin, L., et al. (2018) StpA and Hha stimulate pausing by RNA polymerase by promoting DNA-DNA bridging of H-NS filaments. Nucleic Acids Res, 46, 5525–5546.

71. Shen, B.A., Hustmyer, C.M., Roston, D., et al. (2022) Bacterial H-NS contacts DNA at the same irregularly spaced sites in both bridged and hemi-sequestered linear filaments. iScience, 25, 104429.

72. Jiang, K., Humbert, N., K.K.,S., et al. (2021) The HIV-1 nucleocapsid chaperone protein forms locally compacted globules on long double-stranded DNA. Nucleic Acids Research, 49, 4550–4563.

73. Frykholm, K., Nyberg, L.K. and Westerlund, F. (2017) Exploring DNA–protein interactions on the single DNA molecule level using nanofluidic tools. Integr. Biol., 9, 650–661.

74. Pavlova, E., Kunnath, R.N., van Erp, B., et al. (2025) High-throughput single-molecule nanofluidic studies on B. subtilis Rok protein interaction with DNA. QRB Discov, 6, e17.

75. Hansen, E.E., Lozupone, C.A., Rey, F.E., et al. (2011) Pan-genome of the dominant human gut-associated archaeon, Methanobrevibacter smithii, studied in twins. Proc Natl Acad Sci U S A, 108 **Suppl 1**, 4599–4606.

76. Smith, R., Pende, N., Rifflet, A., et al. (2026) A methanogen hydrolase reveals the structure of archaeal peptidoglycan. Nature, 658, 1047–1056.

77. Casini, I., McCubbin, T., Esquivel-Elizondo, S., et al. (2023) An integrated systems biology approach reveals differences in formate metabolism in the genus Methanothermobacter. iScience, 26, 108016.

78. Laursen, S.P. and Luger, K. (2026) Histone diversity in the archaeal domain of life. Nat Commun, 10.1038/s41467-026-71849-3.

79. Sandman, K., Krzycki, J.A., Dobrinski, B., et al. (1990) HMf, a DNA-binding protein isolated from the hyperthermophilic archaeon Methanothermus fervidus, is most closely related to histones. Proc. Natl. Acad. Sci. U.S.A., **87**, 5788–5791.

80. Bishop, T.C. (2008) Geometry of the nucleosomal DNA superhelix. Biophys J, 95, 1007–1017.

81. Park, J., Kim, J.-J. and Ryu, J.-K. (2024) Mechanism of phase condensation for chromosome architecture and function. Exp Mol Med, 56, 809–819.

82. Wang, H., Yehoshua, S., Ali, S.S., et al. (2014) A biomechanical mechanism for initiating DNA packaging. Nucleic Acids Research, 42, 11921–11927.

83. Erkelens, A.M., Qin, L., van Erp, B., et al. (2022) The *B. subtilis* Rok protein is an atypical H-NS-like protein irresponsive to physico-chemical cues. Nucleic Acids Research, 50, 12166– 12185.

84. Maruyama, H., Prieto, E.I., Nambu, T., et al. (2020) Different Proteins Mediate Step-Wise Chromosome Architectures in Thermoplasma acidophilum and Pyrobaculum calidifontis. Front. Microbiol., 11, 1247.

85. Cajili, M.K.M. and Prieto, E.I. (2022) Interplay between Alba and Cren7 Regulates Chromatin Compaction in Sulfolobus solfataricus. Biomolecules, 12, 481.

86. Aravind, L., Iyer, L.M. and Anantharaman, V. (2003) The two faces of Alba: the evolutionary connection between proteins participating in chromatin structure and RNA metabolism. Genome Biol, 4, R64.

87. Goyal, M., Banerjee, C., Nag, S., et al. (2016) The Alba protein family: Structure and function. Biochim Biophys Acta, 1864, 570–583.

88. Maruyama, H., Shin, M., Oda, T., et al. (2011) Histone and TK0471/TrmBL2 form a novel heterogeneous genome architecture in the hyperthermophilic archaeon *Thermococcus kodakarensis*. MBoC, 22, 386–398.

89. Joyeux, M. and Junier, I. (2020) Requirements for DNA-Bridging Proteins to Act as Topological Barriers of the Bacterial Genome. Biophys J, 119, 1215–1225.

