## Supplementary Information for "The archaeal histone HMfC bridges DNA through tetramerization of its C-terminal coiled-coil"

* To whom correspondence should be addressed. Email: rtdame@chem.leidenuniv.nl

**Supplementary Table S1. Primers used for this study.**

| Primer Name | Plasmid | Sequence (5’ – 3’) |
| --- | --- | --- |
| HMfC ΔC F | pRD647 | TAACTGCTAACAAAGCCCGAAAGGAA |
| HMfC ΔC R | pRD647 | ATACGGATAAACGCTTTCTTTAAACATATCGT |
| HMfC mut-CTD_1 insert F | pRD657 | CTTTAAGAAGGAGATATACATATGGAAGAAAAACTGCCGTTTGC |
| HMfC mut-CTD_1 insert R | pRD657 | TCGCGCTAATCAGGGCCGCACAATCGCTCGCGATCGCTTCCAGA |
| HMfC mut-CTD_2 insert R | pRD657 | TCGCGATCGCTTCCAGATGTTTGATCATCGCTTCTTTCTCTTCAT |
| HMfC mut-CTD vector F | pRD657 | CGGCAGTTTTTCTTCCATATGTATATCTCCTTCTTAAAGTTAAACAAAATTATTTC |
| HMfC mut-CTD vector R | pRD657 | CGCGAGCGATTGTGCGGCCCTGATTAGCGCGATTAAACGCTCAT |

**Supplementary Table S2. Plasmids generated from this study.**

| Name | Backbone | Insert | Resistance | Addgene ID |
| --- | --- | --- | --- | --- |
| pRD647 | pET30 | HMfC Δ75-100 | Kanamycin | XXXXXX |
| pRD657 | pET30 | HMfC R81A K90A D94A E99A | Kanamycin | XXXXXX |

### TPM substrate used for this study

5’TTACTTTCACCAGCGTTTCTGGGTGAGCAAAAACAGGAAGGCAAAATGCCGCAAAAAAGGGAATAA
GGGCGACACGGAAATGTTGAATACTCATACTCTTCCTTTTTCAATATTATTGAAGCATTTATCAGGGT
TATTGTCTCATGAGCGGATACATATTTGAATGTATTTAGAAAAATAAACAAATAGGGGTTCCGCGCAC
ATTTCCCCGAAAAGTGCCACCTGACGTCTAAGAAACCATTATTATCATGACATTAACCTATAAAAATA
GGCGTATCACGAGGCCCTTTCGTCTTCAAGAATTCCGGCGCAAATTCGTGACCAGTTGCATCAGCTGC
GTGAGCTGTTTATCGCAGCATCGTAACAGGATAGTGAAGAAGACTAAGCTTTAATGCGGTAGTTTATC
ACAGTTAAATTGCTAACGCAGTCAGGCACCGTGTATGAAATCTAACAATGCGCTCATCGTCATCCTCG
GCACCGTCACCCTGGATGCTGTAGGCATAGGCTTGGTTATGCCGGTACTGCCGGGCCTCTTGCGGGAT
ATCGTCCATTCCGACAGCATCGCCAGTCACTATGGCGTGCTGCTAGCGCTATATGCGTTGATGCAATT
TCTATGCGCACCCGTTCTCGGAGCACTGTCCGACCGCTTTGGCCGCCGCCCAGTCCTGCTCGCTTCGC
TACTTGG 3’

**Supplementary Table S3. Data collection and refinement statistics for HMfC.** Values for the outer shell are given in parentheses.

| | **HMfC** |
|---|---|
| **Data collection** | |
| Space group | P1 |
| Cell dimensions | |
| $a$, $b$, $c$ (Å) | 41.01, 63.38, 91.59 |
| α, β, γ (°) | 88.60, 83.39, 71.30 |
| Resolution range (Å) | 2.15-45.53 (2.15-2.28) |
| Completeness (%) | 97.2 (94.5) |
| Redundancy | 3.26 (3.09) |
| $\langle I/\sigma(I) \rangle$ | 10.18 (1.44) |
| $R_{meas}$ | 0.084 (1.26) |
| **Refinement** | |
| No. of reflections, working set | 43775 |
| No. of reflections, test set | 2299 |
| Final $R_{cryst}$ | 0.231 |
| Final $R_{free}$ | 0.279 |
| R.m.s. deviations | |
| Bonds (Å) | 0.0129 |
| Angles (°) | 1.765 |

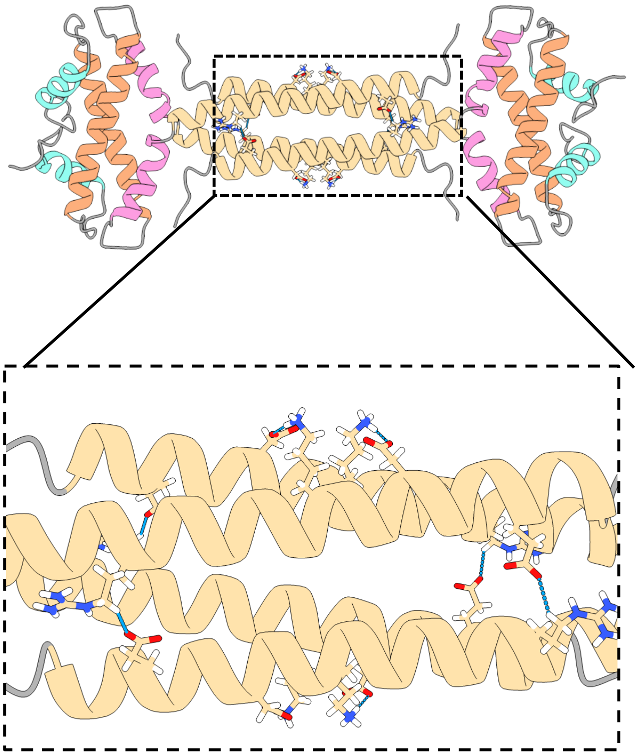

**Supplementary Figure S1.** AlphaFold prediction of HMfC showing conserved residues (R81, K90, D94, E99) interacting to form salt bridges.

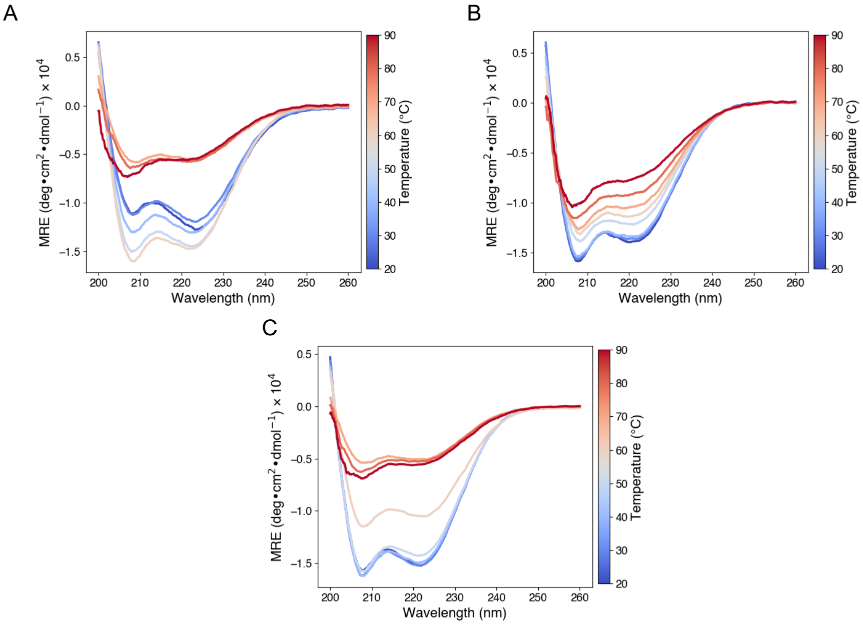

**Supplementary Figure S2.** Thermal stability CD spectra for HMfC (A), HMfCΔC (B), and HMfC mut-CTD (C) obtained at different temperatures ranging from 20 °C to 90 °C with 10 °C increments.

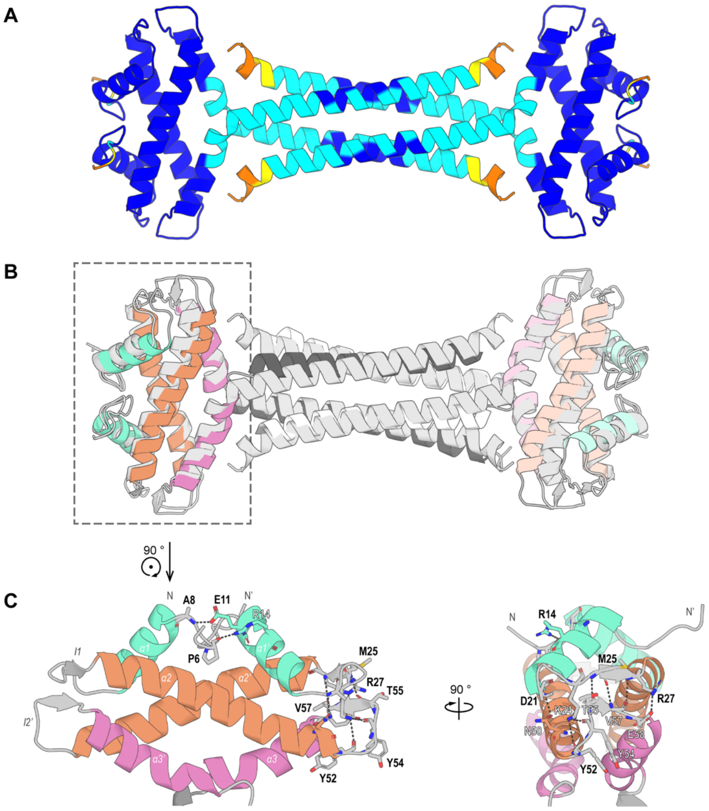

**Supplementary Figure S3.** (A) The AlphaFold prediction of HMfC tetramer colored based on the pLDDT values. (B) Superposition of tetrameric HMfC (PDB: 9TK4, chain E–H) and its AlphaFold prediction (light gray), with an all-atom RMSD of 2.470 Å. The crystal structure is colored consistently with Figure 2A. (C) Close-up view of the dimerization interface formed by the N-terminal histone fold domains. Residues contributing to dimerization are shown as sticks, with hydrogen bonds indicated by dashed lines.

**Commented [FW1]:** OBS

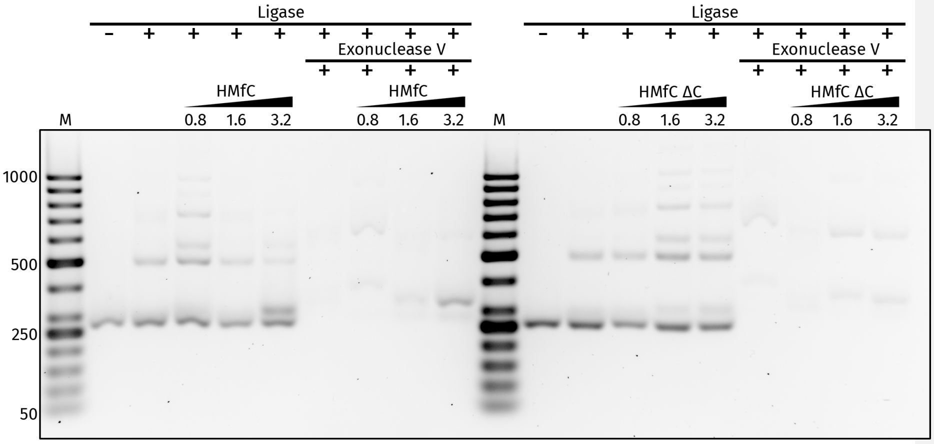

**Supplementary Figure S4. Ligase mediated circularization assay of 240 bp DNA with HMfC and HMfCΔC.** Protein-DNA mass ratios are indicated above each well. Exonuclease V treatment allows circular DNA to be observed.

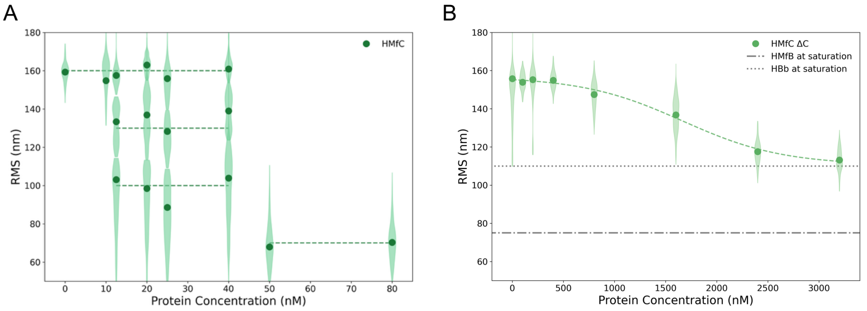

**Supplementary Figure S5.** The RMS values of (A) HMfC and (B) HMfCΔC plotted against increasing protein ratios. Each measurement was done in duplicate and dashed lines are added to guide the eye. TPM data from HMfB (Henneman et al., 2021) and HBb (Hu et al., 2024) are shown as reference.

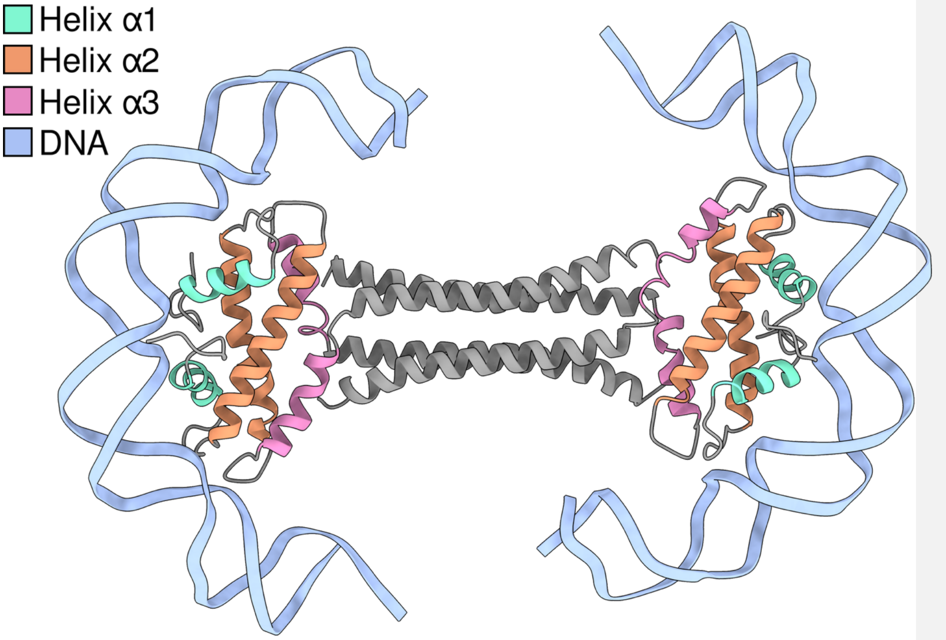

**Supplementary Figure S6.** The starting structure of the MD simulations.

A

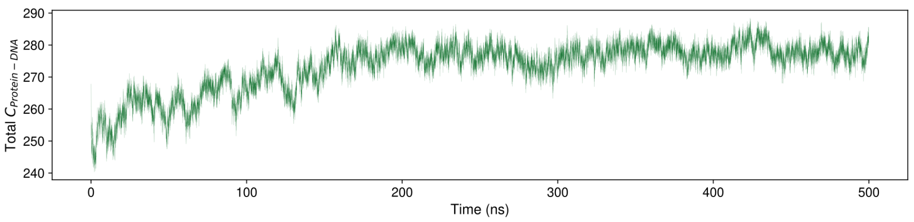

B

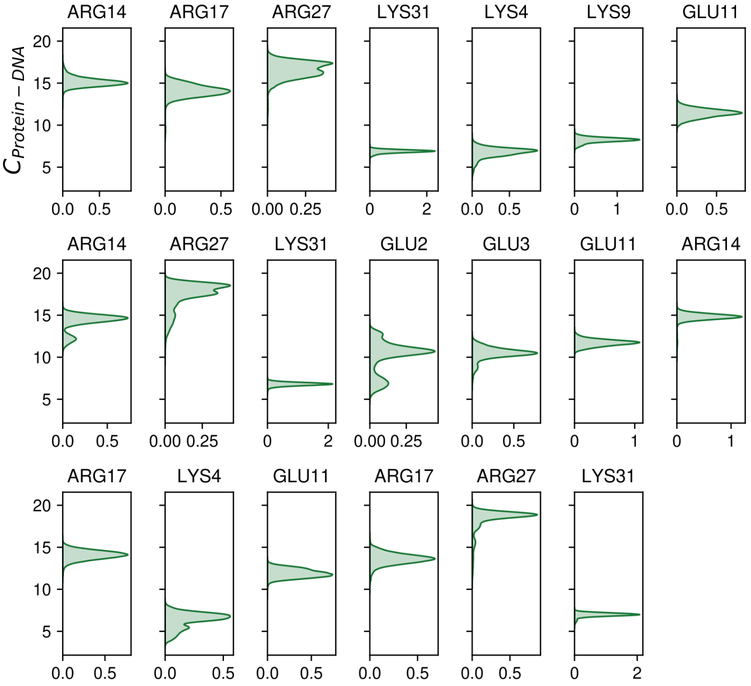

**Supplementary Figure S7.** (a) Total number of protein-DNA contacts during simulation #1. (b) Decomposed density estimates of the number of contacts of each protein residue with respect to the DNA of the second half (250-500 ns) of simulation #1. Only residues with an average number of contacts above 5 are shown. The data for each monomer are concatenated.

A

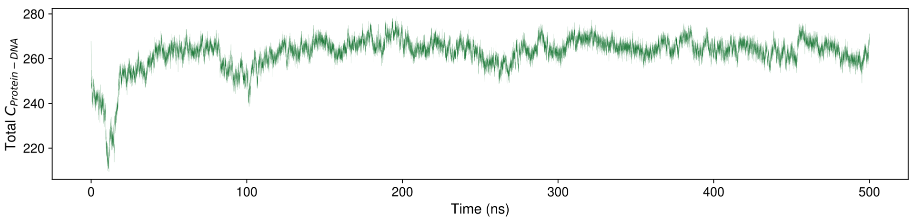

B

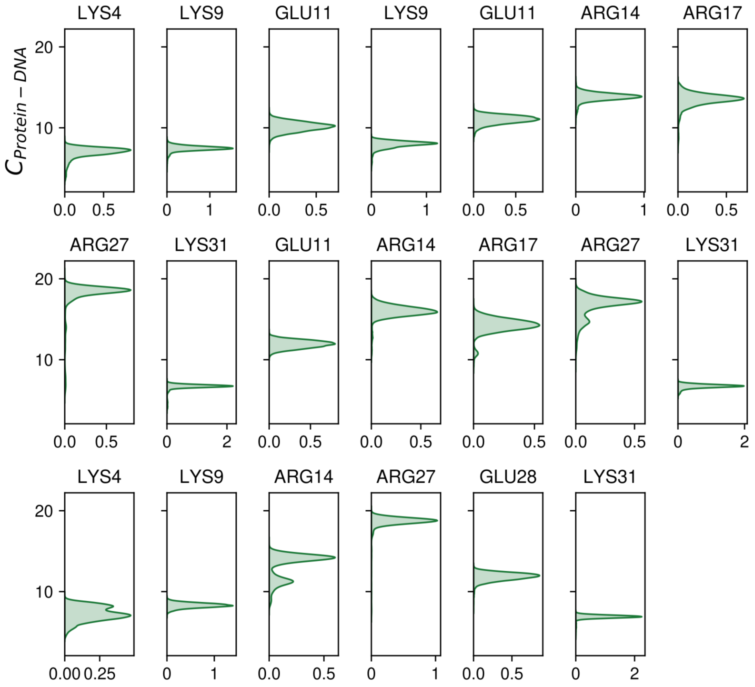

**Supplementary Figure S8.** (a) Total number of protein-DNA contacts during simulation #2. (b) Decomposed density estimates of the number of contacts of each protein residue with respect to the DNA of the second half (250500 ns) of simulation #2. Only residues with an average number of contacts above 5 are shown. The data for each monomer are concatenated.

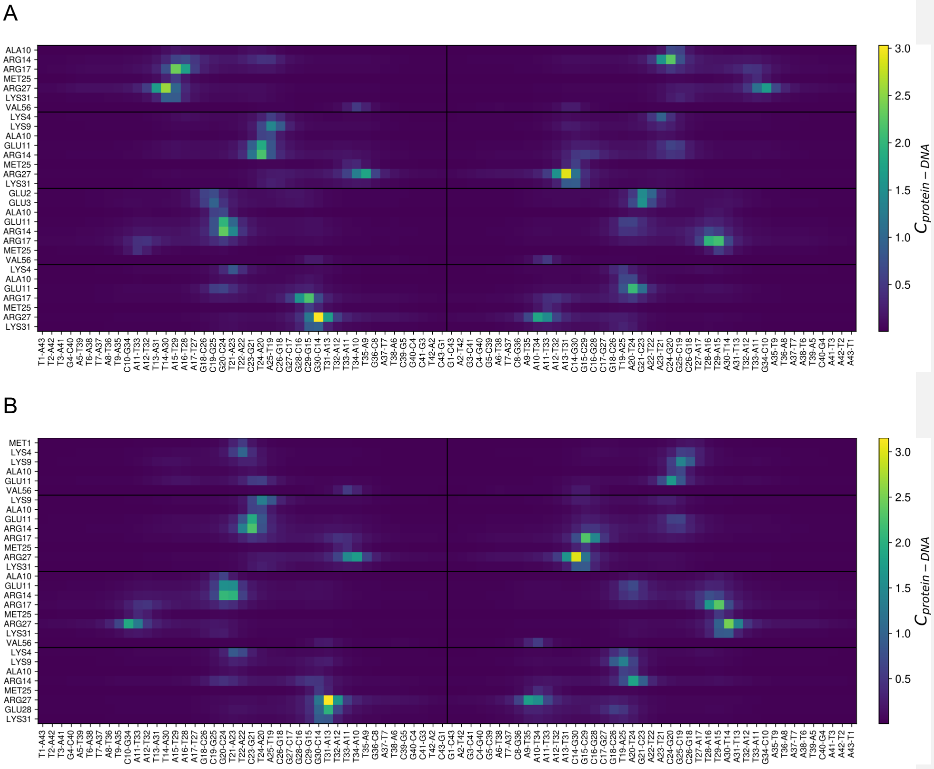

**Supplementary Figure S9.** Heat map of the mean number of contacts of each protein residue with each base pair for the second half (250-500 ns) of simulation (A) #1 and (B) #2. The data for each protein monomer and DNA duplex is concatenated with a black dividing line separating the data of each monomer.

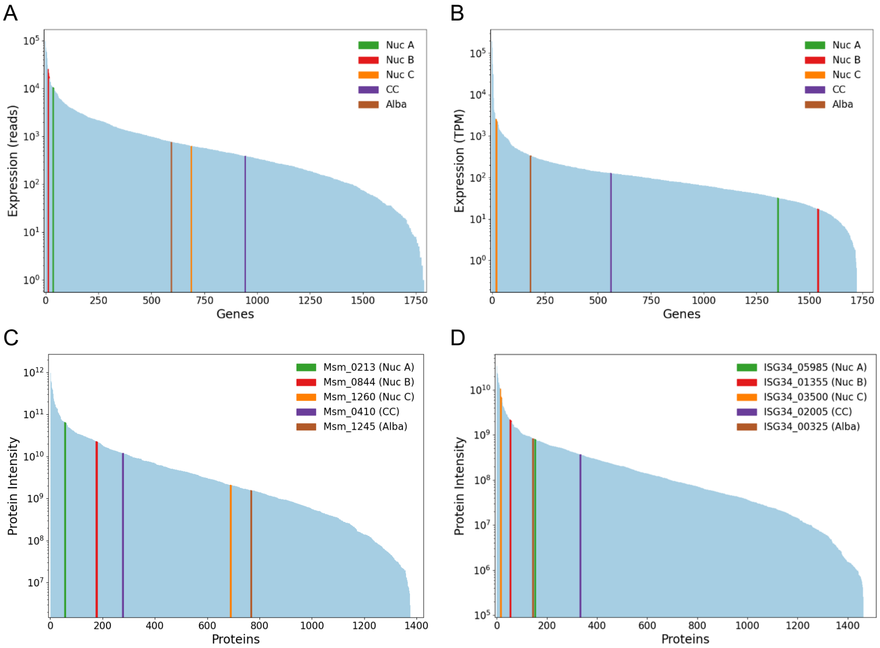

**Supplementary Figure S10. CC histones are detected at the transcript and protein levels in other *Methanobacteria.*** Rank-abundance plots showing transcript abundance **(A, B)**, shown as reads or transcripts per million (TPM), as indicated and protein abundance **(C, D)**. The plots show transcript abundance in *Methanobrevibacter smithii* (A) and *Methanothermobacter marburgensis* (B), and protein abundance in *M. smithii* (C) and *M. marburgensis* (D). Canonical histones HMfA and HMfB, the CC histone HMfC, the NAP Alba, and the nucleosomal histones NucA, NucB and NucC are highlighted.
